# Recall confidence gates hippocampal valuation during planning

**DOI:** 10.64898/2026.12.30.777531

**Authors:** Taekwan Kim, Quentin J.M. Huys, G. Elliott Wimmer, Sang Wan Lee

## Abstract

Planning relies on long-term memory, yet episodic recall can be unreliable. Prior models specify which memories are retrieved, but it remains unclear how the brain decides whether such imperfect memories should guide value computation. Using a novel cued-recall decision task and a metamemory-based reinforcement learning model, we show that recall confidence gates memory access during model-based planning. This access was withdrawn after overconfident recall failures. Participants who reliably calibrated recall confidence and transition beliefs against outcomes relied more on model-based planning. Under stronger memory cues, participants engaged model-based control more flexibly across trials. Hippocampal, but not striatal, valuation supported this memory-dependent flexibility. Ventrolateral prefrontal cortex encoded recall-induced value change and rerouted coupling from hippocampal valuation toward intraparietal incremental learning as recall weakened. Weaker recall engaged parahippocampal–frontopolar coupling for confidence calibration. Our findings identify a neurocomputational mechanism by which metamemory admits episodic memory into valuation or shifts valuation toward incremental learning.

## Introduction

Adaptive decisions often require planning that extends beyond what trial-and-error experience can achieve. Model-based reinforcement learning (RL) accounts for such planning through an internal model of state transitions and outcomes.^1^ Yet in environments that are sparse or rapidly changing, the information needed for effective planning may not be available from ongoing experience alone. Long-term memory can bridge this gap. Retrieved episodes can support sample-efficient value estimation when direct experience is limited, or be replayed to accelerate model-based updating.^2,3^ However, these memory reinstatement processes raise the question of how memory access is controlled during planning. The brain may need to determine not only what can be retrieved, but also whether a retrieved memory is reliable enough to guide prospective value computation.

Recent computational models treat memory access as a control process, in which retrieval is prioritized by contextual similarity, expected utility, and relevance to goals.^3–5^ However, these models do not address whether retrieved memories are sufficiently trustworthy to guide planning. Because episodic recall can be incomplete or distorted, memory-guided planning requires a metacognitive mechanism that evaluates the fidelity of recalled information prior to value computation.^6^

One candidate mechanism is recall confidence, a meta-level estimate of memory recall accuracy.^7–9^ From a Bayesian perspective, confidence reflects a posterior belief about whether a recalled representation is correct given available evidence, and can be updated by postdecisional outcomes.^10–12^ Importantly, confidence also acts as a control signal for subsequent behavior. Low confidence promotes exploration and revision, whereas high confidence stabilizes reliance on the current choice strategy.^13–15^ This suggests that recall confidence may gate whether stored memories are admitted into model-based value computation. Recall outcomes may then determine whether this access is maintained or withdrawn.

For such gating to be effective, recall confidence must be well calibrated (i.e., closely match actual recall accuracy).^8,9^ If confidence is biased or tracks accuracy loosely, the gate admits memories that are likely to be inaccurate. Calibrating recall confidence is a feedback-driven process because recall accuracy can only be inferred from whether memory-guided actions produce expected outcomes. Besides recall confidence, memory-guided planning also depends on transition beliefs about how actions lead to future states.^4^ Likewise, these beliefs are calibrated through experience. How reliably the two beliefs are calibrated may determine the extent to which episodic recall supports model-based planning. Prior work has shown that people adjust their reliance on episodic memory when incremental value estimates are uncertain.^16,17^ However, whether the calibration reliability of both beliefs shapes reliance on model-based planning has not been addressed.

While this computational framework outlines metamemory-guided planning, its biological implementation remains unknown. The framework would involve neural systems for confidence-gated recall, memory-derived valuation, and feedback-driven calibration. The hippocampus constructs value from retrieved memories, supporting model-based planning.^18–20^ However, how confidence gates recall is unclear. While the parahippocampal gyrus has been shown to track recall confidence,^21,22^ this metacognitive monitoring may not by itself translate retrieved memories into changes in action values. The inferior frontal gyrus (IFG) is a candidate for a separate system that performs this computation because it interacts with the medial temporal lobe to access memories and select which retrieved memories guide behavior.^23,24^ We hypothesized that the IFG encodes this recall-induced value change. The IFG also arbitrates between model-based and model-free systems according to the reliability of their predictions.^25,26^ Because the balance between episodic memory and incremental learning depends on their relative uncertainty,^16,17^ we further hypothesized that the IFG routes valuation from episodic memory toward incremental learning when recall is uncertain.

Under the Bayesian account, confidence can be updated by postdecisional outcomes.^12^ Thus, recall confidence may be calibrated not by the parahippocampal gyrus alone but through its interaction with a region that provides outcome feedback. One candidate is the frontopolar cortex, which is implicated in retrospective monitoring of outcomes and in adjusting future behavior accordingly.^27,28^ We asked whether the coupling between the two regions is involved in this calibration.

To investigate how the brain implements this metamemory-guided planning, we combined a novel cued-recall sequential decision task with a metamemory-based reinforcement learning (MMRL) model. This approach allowed us to test how recall confidence and postdecisional revision regulated memory access and reliance on model-based control. Using model-based fMRI, we tested the hypothesized roles of the prefrontal–medial temporal circuits. Our study provides a neurocomputational account of how metamemory regulates planning.

## Results

### A cued-recall decision task to probe memory-guided planning

We hypothesized that recall confidence gates the use of retrieved memory in planning (gating) and that recall outcomes revise this use (revision). To test these hypotheses, we developed a three-stage paradigm in which all tasks shared the same two-step decision tree (Fig. 1A,B). On Day 1, participants learned the transition probabilities and coin values (standard reward table) in a standard two-step decision task without memory cues and goal conditions (Fig. S1). This knowledge was sufficient to plan the standard trajectory, which yielded the highest expected value without a bonus. Within the same tree, we defined nine bonus trajectories that diverged from the standard trajectory (Fig. S2). Each bonus trajectory ended at a bonus-added coin (+5) and was associated with a memory cue (Fig. 1A, animal image). In an associative encoding task, participants learned these cue-trajectory associations under deterministic transitions, which removed transition uncertainty during learning (Fig. S1). On Day 2, participants performed the cued-recall two-step decision task, in which the bonus trajectory of the presented cue became the highest-value option. Because the bonus trajectory changed with each cue, planning toward the bonus depended on recalling the cue-trajectory association. Choices therefore indicated whether recalled memory guided planning on each trial.

**Fig. 1.**
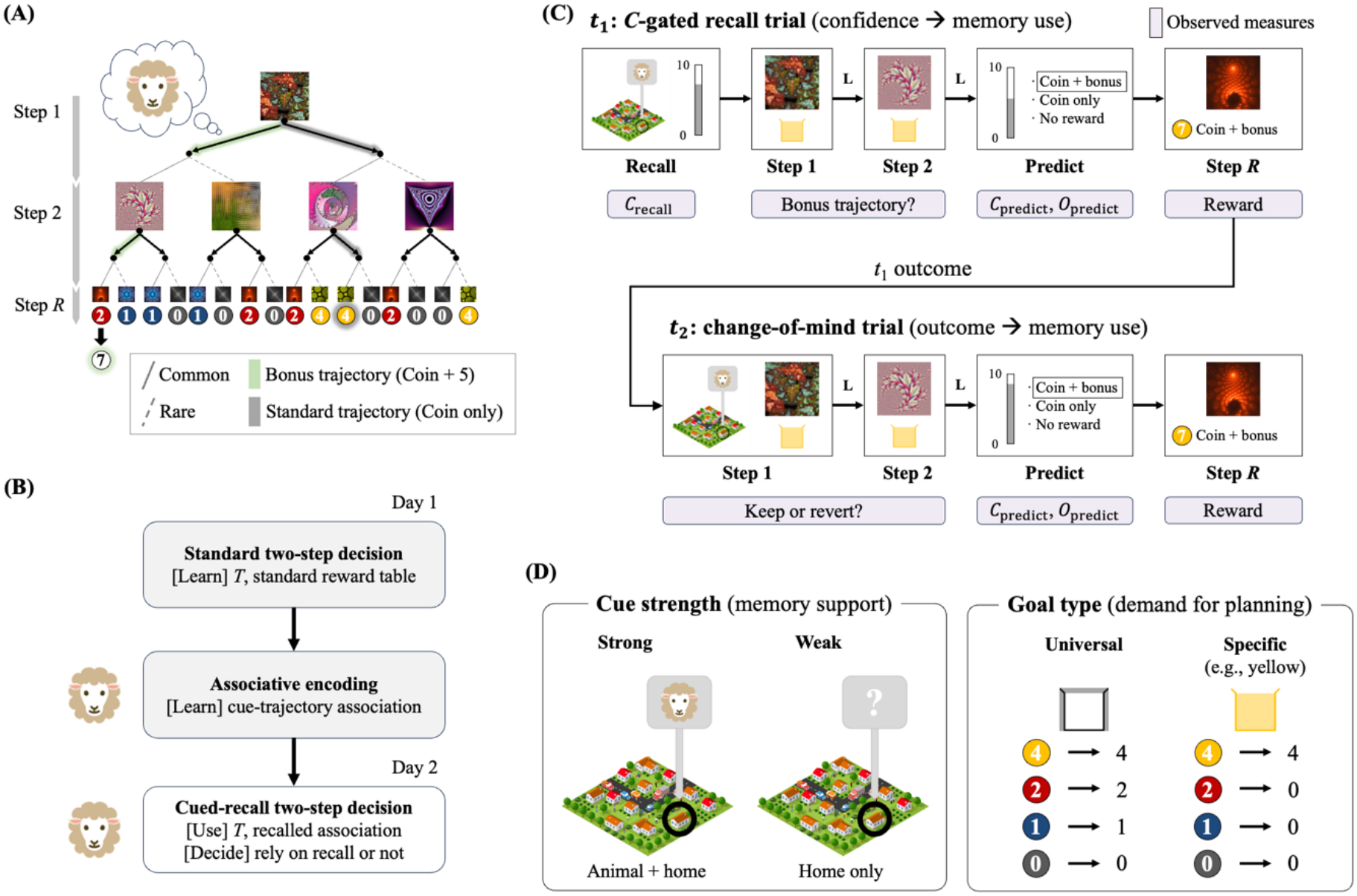
Task paradigm of recall-based sequential decision-making. **(A)** Decision tree with standard and bonus trajectories. States were represented by fractal images. At Step 1 and Step 2, participants chose left or right. Each choice led to one of two next states through a common (70%) or rare (30%) transition. Each terminal state at Step *R* yielded a coin, and numbers denote coin values. Coin values without the bonus form the standard reward table under which the standard trajectory (gray highlight) had the highest expected value. When a memory cue (e.g., sheep) was presented, a bonus of 5 was added to the coin at the end of its associated trajectory (bonus trajectory; green highlight), giving this trajectory the highest expected value. **(B)** Study procedure. The study consisted of three tasks, all performed on the same decision tree. On Day 1 (gray boxes), participants learned the transition structure (*T*) and the coin obtainable at each terminal state (i.e., standard reward table) in the standard two-step decision task. Then, they learned the bonus trajectory associated with each memory cue in the associative encoding task, where memory cues (e.g., sheep) were first introduced. Details of both tasks are shown in Fig. S1. On Day 2 (white box), participants performed the cued-recall two-step decision task based on what they had learned on Day 1. **(C)** Cued-recall two-step decision task. A memory cue was presented on every trial, and each cue was repeated on two consecutive trials. On the first trial (*t*_1_; *C*-gated recall trial), participants recalled the bonus trajectory associated with the cue (Fig. S2) and reported their confidence in recall (*C*_recall_) before making choices at Step 1 and Step 2. On the second trial (*t*_2_; change-of-mind trial), the same cue was presented at Step 1 without a confidence report. Arrows in parentheses denote the process examined on each trial (gating at *t*_1_ and revision at *t*_2_). On both trials, participants predicted the outcome (*O*_predict_) and reported confidence in this prediction (*C*_predict_) before it was revealed at Step *R*. Vertical bars denote the 0–10 confidence scale. Purple boxes denote observed measures at each step. Choices (L or R) at Steps 1 and 2 indicated whether participants followed the bonus trajectory on *t*_1_, and whether they kept following it or reverted to the standard trajectory on *t*_2_. Reward denotes the value obtained at Step *R*. In this example, participants followed the bonus trajectory in (A) on both trials under a specific goal (yellow box; see D). The bonus coin was displayed in the color of the current goal box. Detailed procedure, including fixation and inter-trial intervals, is depicted in Fig. S3. **(D)** 2-by-2 task design of the cued-recall decision task. Parentheses denote what each factor was designed to vary. Cue strength varied the information available for recall. Strong cues presented the animal (e.g., sheep) above its home location (black circle) on the map, whereas weak cues hid the animal (?) and presented only its home location. Weak cues required participants to infer the animal. Goal type was indicated by the collection box. Arrows map each coin to the reward obtained under each goal. Under the universal goal (white box), every coin was rewarded by its value. Under specific goals (e.g., yellow box), only coins matching the box color were rewarded.

Each cue was presented on two consecutive trials to test gating and revision separately (Fig. 1C). On the first trial (*t*_1_), participants reported prospective confidence in recall (*C*_recall_) before making choices. This confidence-gated (*C*-gated) recall trial tested gating (i.e., whether confidence determined if the recalled trajectory was used for planning; Fig. 1C, Upper). On the second trial (*t*_2_), participants could either keep following the bonus trajectory or revert to the standard trajectory. This change-of-mind trial tested revision (i.e., whether the outcome of *t*_1_ changed reliance on recall, particularly after overconfident recall failures; Fig. 1C, Lower). On both trials, participants predicted the outcome (*O*_predict_) and reported confidence in this prediction (*C*_predict_). Predictions indicated whether participants expected to obtain the bonus. Because prediction confidence reflected expectations about the outcome rather than the memory itself, it provided a comparison signal to test whether gating was specific to recall confidence.

Two factors were crossed within the cued-recall decision task (Fig. 1D). Cue strength varied the information available for recall by presenting the home location of each animal cue either with the animal (strong) or without it (weak). This manipulation was designed to vary recall confidence. Like prior work on arbitration between model-based and model-free control,^25,26^ goal type varied the demand for planning. Under the universal goal, every coin was rewarded by its value. Without considering the bonus, a single trajectory was always the best option under this goal. Under specific goals, only coins matching the box color were rewarded, which made the standard trajectory differ with each color. Because the box color changed across trials, participants needed to recompute it using the transition structure. On the other hand, the coin at the end of the bonus trajectory was always displayed in the current box color. When the bonus was considered, the bonus trajectory was always the best option under both goal types. Therefore, crossing the two factors separated the support for recall from the general demand for planning.

### Cue strength selectively modulates recall confidence judgment

We first tested whether the encoding task established cue-trajectory memories and manipulated recall confidence. In memory tests following each associative encoding session, both recall confidence (*t*_strong_ = 5.7, *t*_weak_ = 7.3, *p*s < .001) and recall accuracy (*t*_strong_ = 4.5, *t*_weak_ = 5.9, *p*s < .001) increased from the first to the second session across both strong and weak cues (Fig. 2A). These increases indicated successful learning of cue-trajectory associations.

**Fig. 2.**
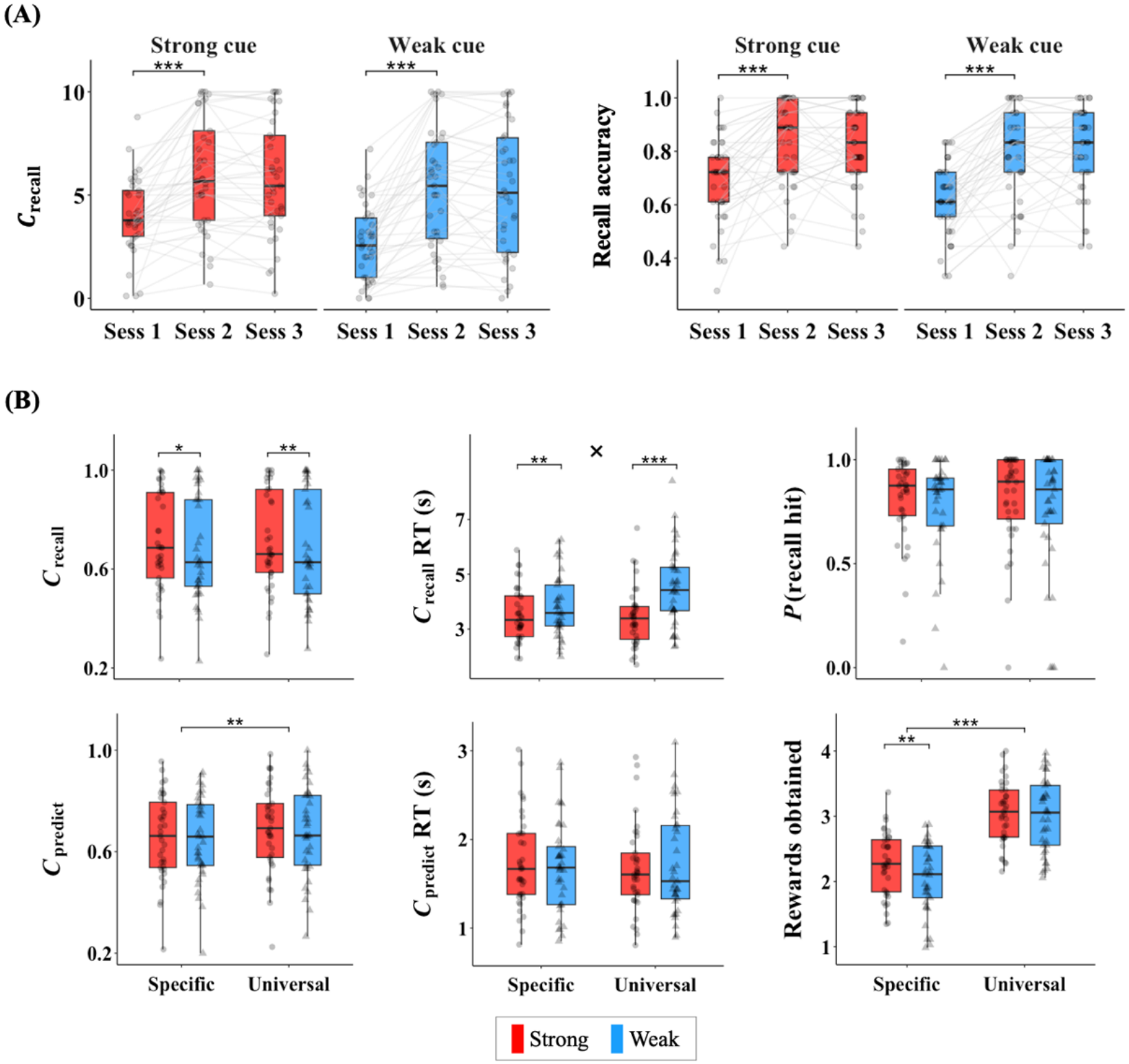
Model-agnostic behavior across task conditions. **(A)** Recall confidence (*C*_recall_) and recall accuracy measured in the memory test following each associative encoding session, shown as within-session averages for strong (red) and weak (blue) cue conditions. Brackets denote comparisons between the first and second sessions. Gray lines denote paired observations across sessions. **(B)** Behavioral measures in the cued-recall decision task for each goal type (x-axis) and cue strength (color). **Top**: *C*_recall_ (rescaled to 0–1), *C*_recall_ response time (RT), and the probability of a recall hit. *P*(recall hit) was defined as choosing the bonus trajectory on trials in which participants predicted coin plus bonus. **Bottom**: outcome-prediction confidence (*C*_predict_), *C*_predict_ RT, and mean reward per trial. Brackets within a goal type denote post hoc comparisons between cue strengths, and brackets spanning goal types denote the main effect of goal type. × denotes a significant interaction between the two factors. Points denote individual participants. Box plots show the median and interquartile range. * *p* < .05, ** *p* < .01, and *** *p* < .001.

During the cued-recall decision task, recall confidence was higher for strong than weak cues (Fig. 2B; *F*(1,36) = 7.6, *p* = .009) regardless of goal type (*p*_specific_ = .02, *p*_universal_ = .006). This judgment was also slower for weak than strong cues (*p*_specific_ = .006, *p*_universal_ < .001). This cue strength effect was more pronounced under the universal goal (interaction effect; *F*(1,36) = 28.5, *p* < .001). We measured the probability of a recall hit, defined as following the bonus trajectory on trials when participants predicted coin plus bonus. Unlike recall confidence, the probability of a recall hit was not significantly affected by cue strength (*F*(1,36) = 3.9, *p* = .05). This dissociation indicates that recall confidence deviated from recall accuracy even though participants were able to recall the bonus trajectory comparably well under both cue strengths.

Outcome-prediction confidence showed a different pattern. Participants were more confident in outcome predictions under universal than specific goals, independent of cue strength (Fig. 2B; *F*(1,36) = 12.5, *p* = .001). Unlike recall-confidence judgments, the response time of outcome-prediction judgments was affected by neither cue strength nor goal type (*F*(1,36) ≤ 0.74, *p* ≥ .40). Rewards obtained were also higher under universal than specific goals (*F*(1,36) = 210, *p* < .001) and were further enhanced by strong cues under specific goals (*p*_specific_ = .003, *p*_universal_ = .53). Overall, goal type and cue strength had distinct effects on the decision task. Goal type set the demand for recomputing the standard trajectory, whereas cue strength selectively modulated the support for accessing the bonus trajectory.

### Metamemory-based reinforcement learning explains recall-based decision dynamics

Having established that recall confidence was sensitive to cue strength, we next asked how this confidence signal could control planning. We developed an MMRL model that extends a hybrid model-based/model-free RL model with metamemory modules (Fig. 3A). Hybrid models chose actions from a weighted sum of model-based and model-free action values (*Q*_Hyb_), where the weight on model-based values (hereafter, model-based weight, *ω*) was estimated for each participant. The model-based planner computed action values by forward planning, which applied Bellman backup to learned transitions and a reward table. In MMRL, recall confidence determined whether this table was the standard reward table or the cue-dependent reward table, which added the bonus associated with the cue. We refer to the use of the cue-dependent table as memory access.

**Fig. 3.**
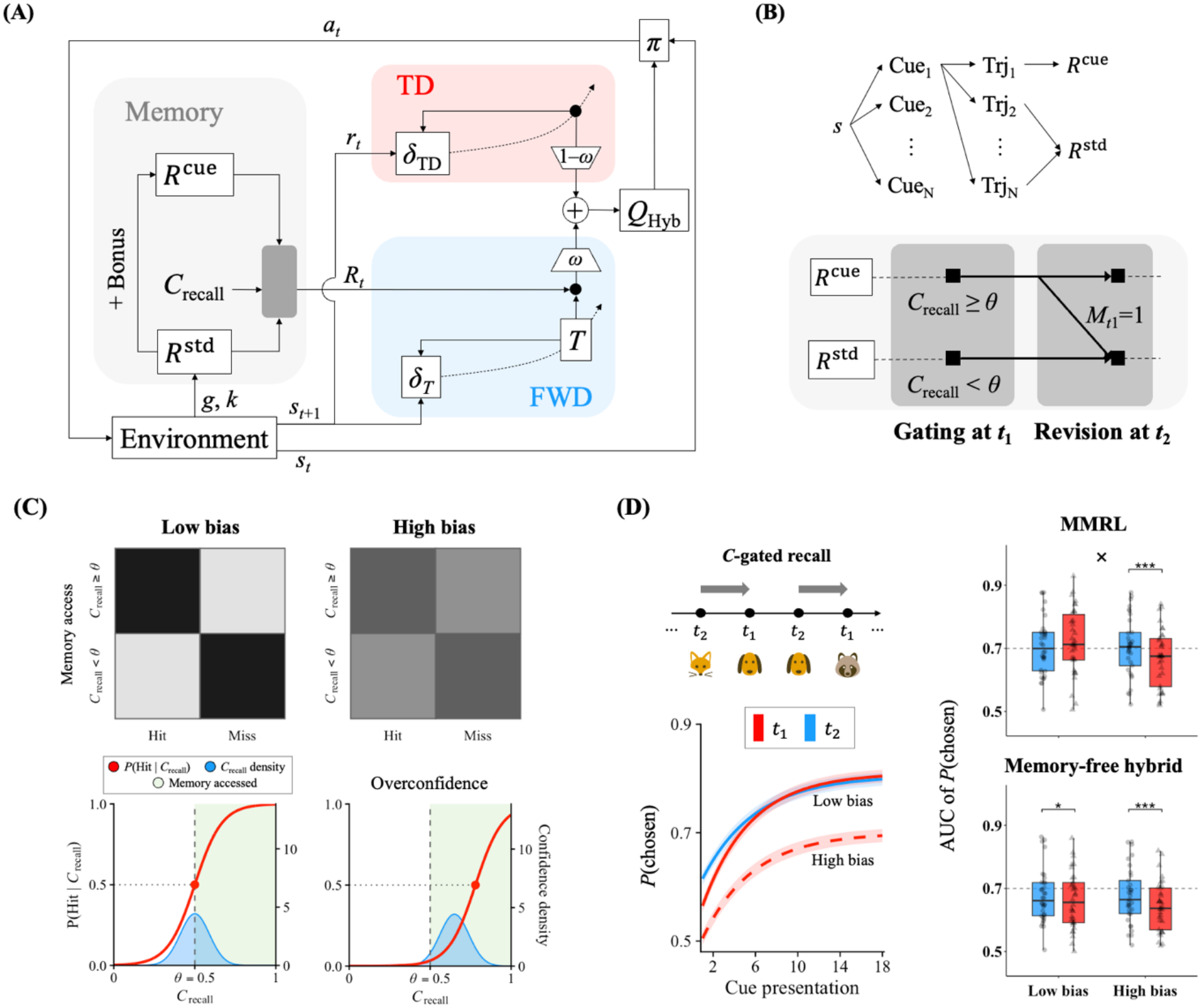
Metamemory-based reinforcement learning model and its model check. **(A, B)** Schematic of the metamemory-based reinforcement learning (MMRL) model. **(A)** The model combines a model-free temporal difference learner (TD) and a model-based forward planner (FWD). Black circles denote the action values of each system (*Q*_MF_ and *Q*_MB_). The TD learner updates *Q*_MF_ by reward prediction errors (*δ*_TD_). The forward planner computes *Q*_MB_ by Bellman backup from the reward table selected in the memory module (*R*_*t*_) and the transition structure (*T*), which is learned from state prediction errors (*δ*_*T*_). Dashed curves passing through an element denote its update by the prediction error. The two action values are combined into integrated action values (*Q*_Hyb_) by a weighted sum with the model-based weight (*ω*). The hybrid policy (*π*) applies a softmax to *Q*_Hyb_ to generate the action (*a*_*t*_). All values and prediction errors are indexed by the current state and action (*s*_*t*_, *a*_*t*_). The memory module (light gray) holds the standard reward table (*R*^std^) and the cue-dependent reward table (*R*^cue^), which adds a bonus to *R*^std^. Both tables are set by the goal (*g*) and memory cue (*k*) of the current trial. Within this module, the metamemory component (dark gray) receives the reported recall confidence (*C*_recall_) and selects one of the two tables as *R*_*t*_. Its two modules, gating and revision, are detailed in panel B. **(B)** Metamemory modules in MMRL. **Upper**: The same state *s* can be paired with different memory cues (Cue_1, 2, …, *N*_), each linked to a bonus trajectory. For a given cue, its bonus trajectory (e.g., Trj_1_ for Cue_1_) yields *R*^cue^, whereas other trajectories yield *R*^std^. **Lower**: Selection of the reward table (black markers; *R*_*t*_ in panel A) across the two consecutive trials of a cue pair. On the *C*-gated recall trial (*t*_1_), gating selects *R*^cue^ when *C*_recall_ reaches the recall confidence threshold (*θ*) and *R*^std^ otherwise. On the following change-of-mind trial (*t*_2_), revision returns the planner to *R*^std^ after an overconfident miss (*M*_*t*1_ = 1; memory accessed but the bonus trajectory not followed on *t*_1_) when a standard reward was nonetheless secured under a specific goal. Otherwise, the table selected on *t*_1_ is kept. **(C, D)** Model check for confidence-gated recall. Cues were split into low- and high-bias groups at the within-subject mean of absolute confidence bias (i.e., mean |*C*_recall_ − recall hit|). **(C)** Schematic of how absolute confidence bias affects confidence-gated memory access. **Upper**: Joint distribution of the model’s memory access decision (*C*_recall_ ≥ *θ* vs. *C*_recall_ < *θ*), which determines whether it predicts a bonus-trajectory choice, and the participant’s recall outcome (Hit vs. Miss). Darker cells denote higher proportions. For low-bias cues, the mass on the diagonal indicates that the model’s access decisions coincide with participants’ recall outcomes. For high-bias cues, the inflated off-diagonal cells indicate mismatches. The model withholds access on hits (underconfidence) or accesses memory on misses (overconfidence). **Lower**: The probability of a recall hit as a function of *C*_recall_ (red curve) and the *C*_recall_ density (blue). The dashed vertical line marks *θ* (0.5 in this example), and the green region marks the confidence range in which memory is accessed. The red point marks the confidence at which hit probability reaches 0.5. For low-bias cues, this point coincides with *θ*. Thus, memory is accessed where recall is more likely to succeed than fail. Under overconfidence (an example of high bias), memory is accessed on most trials because most of the confidence density lies above *θ*. However, hit probability reaches 0.5 only well above *θ*. **(D) Upper left**: Gray arrows mark cue switches from *t*_2_ of one cue to *t*_1_ (*C*-gated recall trial) of the next cue, across which model fit was compared. **Lower left**: Expected learning curves of the model-predicted probability of the observed choice (*P*(chosen)) under confidence-gated recall, plotted against cue presentation number. Red lines denote *t*_1_ for low-bias (solid) and high-bias (dashed) cues, and the blue line denotes *t*_2_ as a common reference. For low-bias cues, fit at *t*_1_ is expected to remain close to that at *t*_2_ as cue presentations accumulate. For high-bias cues, fit at *t*_1_ is expected to remain below that at *t*_2_. **Right**: Area under the curve (AUC) at *t*_2_ and *t*_1_ for MMRL and the memory-free hybrid model, shown separately for low- and high-bias cues. Brackets denote post hoc comparisons between *t*_2_ and *t*_1_. Horizontal dashed lines mark 0.7 as a reference. Points denote individual participants. * *p* < .05, ** *p* < .01, and *** *p* < .001. × denotes a significant interaction between trial type and bias.

To test whether memory access is gated by recall confidence and revised by recall outcomes, MMRL implemented two metamemory modules (Fig. 3B). First, the planner accessed the cue-dependent reward table on *t*_1_ when recall confidence reached a threshold *θ* (gating). Second, the recall outcome on *t*_1_ determined whether the planner kept this access or returned to the standard reward table on *t*_2_ (revision).

Model comparison supported MMRL over 10 alternative models (Fig. S4). The reference model was a model-free learner that stored action values separately for each cue, as it could acquire cue-specific choices without memory access or planning. Hybrid models fit significantly better than this reference when *C*_recall_ determined whether the planner used the cue-dependent reward table. Among planners without the model-free learner, *C*_recall_-gated access outperformed never accessing this table (memory-free), always accessing it (ungated), and gating by *C*_predict_. Fit improved further when the planner returned to the standard reward table after an overconfident miss, in which memory was accessed but the bonus trajectory was not followed. Both the metamemory modules (Fig. S5) and the parameters of MMRL (Fig. S6) were recoverable from simulated behavior. Detailed results are described in Supplementary Results.

To show that the fit gain of *C*_recall_-gated access arises from the gating mechanism, we conducted a model check based on the model prediction. On a cue-switched trial (*t*_1_), MMRL predicts a bonus-trajectory choice when recall confidence reaches the recall confidence threshold *θ* and a standard-trajectory choice otherwise. These predictions match human choices when a participant’s confidence reflects whether recall will succeed (Fig. 3C, low bias). When confidence is biased, the model misses bonus-trajectory choices that participants make (underconfidence) or predicts those choices that they fail to make (overconfidence; Fig. 3C, high bias). Accordingly, we stratified cues within each participant by absolute confidence bias, computed for each cue as the mean absolute difference between *C*_recall_ and the recall hit across trials. Cues were then split at the within-subject mean. If the gating assumed by MMRL operates in humans, model fit should be preserved across a cue switch for low-bias cues but decrease for high-bias cues (Fig. 3D, left). By contrast, the memory-free hybrid model, which lacks the gating module, should show a decline for both irrespective of absolute confidence bias.

We computed the area under the curve (AUC) of the probability of the observed choice and compared the last trial of a cue pair (*t*_2_) with the first trial of the next cue (*t*_1_). MMRL showed a significant trial × bias interaction (Fig. 3D, right; *F*(1,36) = 8.7, *p* = .006). Model fit was preserved across the cue switch for low-bias cues but declined for high-bias cues (*p*_low_ = .52, *p*_high_ < .001). By contrast, the memory-free hybrid model showed no significant interaction (*F*(1,36) = 2.3, *p* = .13). Fit declined across the cue switch regardless of absolute confidence bias (*p*_low_ = .028, *p*_high_ < .001). Thus, memory-guided decisions were better explained when memory access was gated by well-calibrated confidence.

### Confidence-gated recall and change-of-mind reproduce human choice signatures

The model check evaluated how well MMRL predicted observed choices. It leaves open whether the metamemory modules generate the choices that characterize human behavior. Thus, we simulated choices from a family of model-based planners that differed only in when they accessed the cue-dependent reward table (Methods and Table S1). Because these planners did not include the model-free learner, any choice pattern they reproduced can be attributed to memory access rather than to action values learned separately for each cue. Each fitted model generated choices while the cue sequence and recall confidence were held to the values each participant experienced. The gating module predicts a prospective decision for memory access (Fig. 4A). On a cue-switched trial, the planner should pursue the bonus trajectory when recall confidence reaches the threshold and the standard trajectory when it does not. Human choices showed this dependence, in which the bonus trajectory was chosen more often when confidence was above than below *θ* (Fig. 4B; *t* = 4.3, *p* < .001). The memory-free and ungated access planners showed no such separation. The separation emerged once memory access was gated by recall confidence in the other two models (*t*_Gated_ = 7.5, *t*_Gated+Revision_ = 6.7, *p*s < .001).

**Fig. 4.**
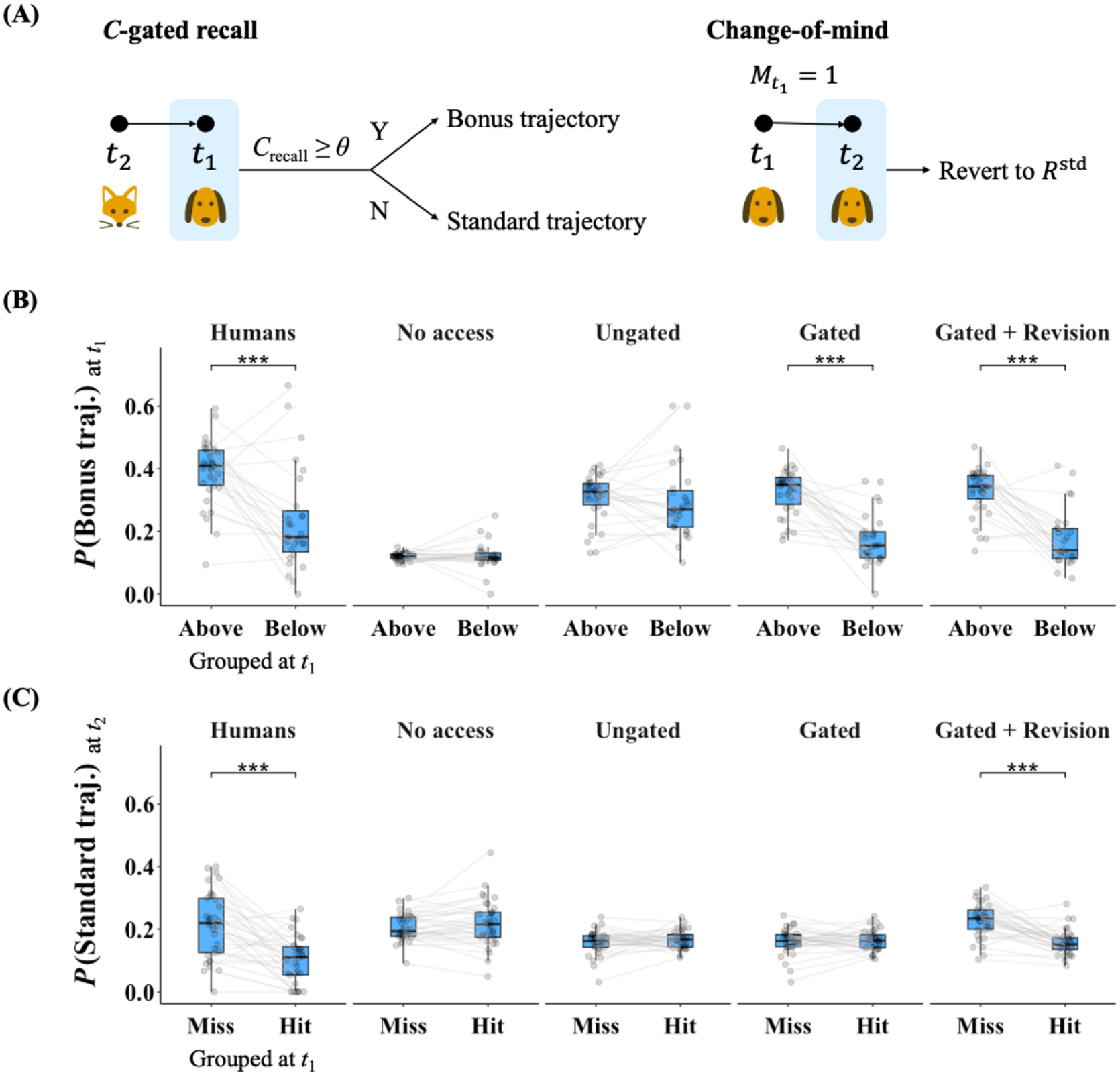
Simulation-based validation of the metamemory modules. **(A)** Choice predicted by each metamemory module. **Left** (*C*-gated recall trial): the planner selects the bonus trajectory when recall confidence reaches threshold (*C*_recall_ ≥ *θ*) and the standard trajectory otherwise on a cue-switched trial (*t*_1_). **Right** (Change-of-mind trial): following an overconfident miss on *t*_1_ (*M*_*t*1_=1), postdecisional revision returns the planner to the standard reward table (*R*^std^) on the cue-repeated trial (*t*_2_) and selects the standard trajectory. Animal cues denote whether the cue was switched or repeated. Blue shading marks the trial on which the choice is predicted. **(B)** *C*-gated recall. Proportion of bonus trajectory choices on the switched trial, grouped by whether recall confidence reached *θ* on that trial (above vs. below). In all columns, *θ* was the participant’s fitted threshold in MMRL. Columns show human participants and four model-based planners that differ only in when they access the cue-dependent reward table: No access (memory-free planner), Ungated, Gated (recall confidence-gated access), and Gated + Revision (recall confidence-gated access with postdecisional revision). See Table S1 for model details. **(C)** Change-of-mind. Proportion of standard trajectory choices on the repeated trial (*t*_2_), grouped by the recall outcome on the preceding *t*_1_ trial (overconfident miss vs. hit) among *t*_1_ trials with memory access. Columns are as in (B). Model behavior was generated by simulating each fitted model. Brackets denote paired comparisons between the two groups. Points and gray lines denote individual participants and their paired observations, respectively. * *p* < .05, ** *p* < .01, and *** *p* < .001.

The revision module predicts that the planner should switch to the standard trajectory on the repeated cue after an overconfident miss (Fig. 4A). Human choices again matched this prediction. Participants chose the standard trajectory more often following a miss than a hit on the preceding trial (Fig. 4C; *t* = 5.4, *p* < .001). None of the planners without revision distinguished misses from hits. Only the planner that included the revision module reproduced this choice pattern (*t* = 6.4, *p* < .001). Together, these simulations show that confidence-gated access and postdecisional revision are required to capture memory-guided planning in humans.

### Reliable belief calibration supports model-based control

In MMRL, model-based planning depends on two beliefs. Recall confidence gates access to the cue-dependent reward table, and a belief about the transition structure supports forward planning (Fig. 5A, left). Both beliefs are calibrated toward their ground truth through outcomes. We quantified how reliably each belief was calibrated (calibration reliability, *κ*) as the density of its trial-wise bias distribution (i.e., deviation between belief and ground truth) evaluated at zero (Fig. 5A, middle). High *κ* indicates that a belief stays consistently close to the truth across trials. The ground truth was the recall hit for recall confidence and the true transition probability for transition beliefs. We also report bias magnitude, the absolute mean bias. Whereas bias magnitude captures only the mean deviation, *κ* is also influenced by trial-by-trial variability. Because model-based value estimates are only as trustworthy as the beliefs that compose them, we expected that participants with more reliably calibrated recall confidence and transition beliefs would rely more on model-based control (Fig. 5A, right).

**Fig. 5.**
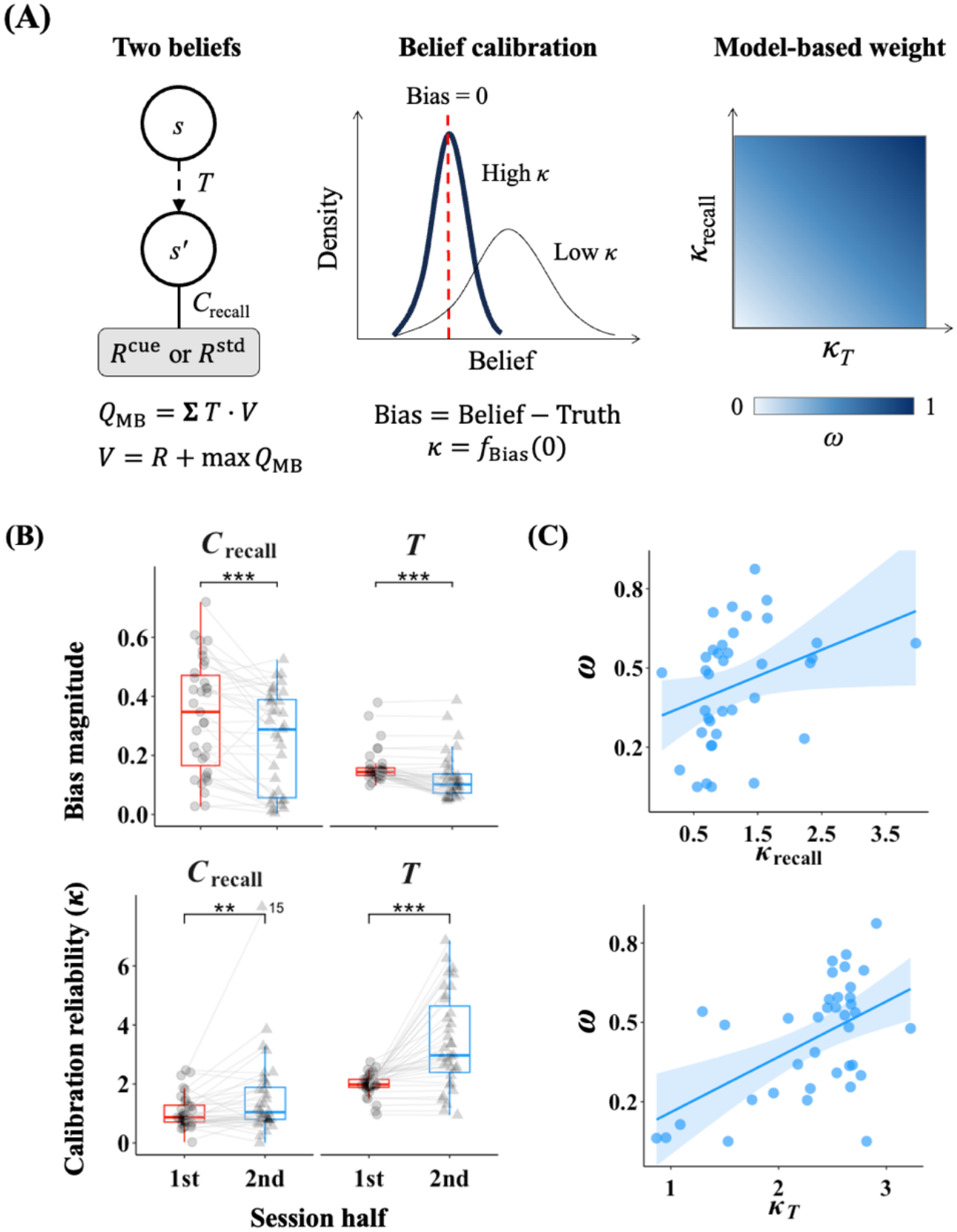
Calibration reliability and model-based control. **(A)** Two beliefs underlying model-based control. **Left**: the model-based planner computes the action value (*Q*_MB_) from a belief about the transition structure (*T*) and a reward table (*R*). Recall confidence (*C*_recall_) gates whether *R* is the cue-dependent or standard table. *Q*_MB_ is the sum of next-state values (*V*) weighted by the transition probabilities *T*(*s, a, s′*) from state *s* to next state *s′* given action *a*, where *V* adds the reward of the next state to its maximum action value. **Middle**: calibration reliability (*κ*) for a given belief was defined as the density of its bias distribution evaluated at zero. Truth is the recall hit for *C*_recall_ and the true transition probability for *T*. The red dashed line marks the truth, where bias is zero. High *κ* indicates that the bias is consistently small across trials, while low *κ* indicates large and varying bias. **Right**: hypothesized model-based weight (*ω*) as a joint function of recall-calibration reliability (*κ*_recall_) and transition-calibration reliability (*κ*_*T*_). **(B)** Bias magnitude (top) and calibration reliability (bottom) of *C*_recall_ and *T* in the first (red) and second (blue) halves of the six decision-task sessions. Brackets denote comparisons between the two halves. Points and gray lines denote individual participants and paired observations, respectively. **(C)** Relationship of *ω* with *κ*_recall_ (top) and *κ*_*T*_ (bottom) across participants. Lines and shaded areas denote linear fits and 95% confidence intervals, respectively. * *p* < .05, ** *p* < .01, and *** *p* < .001.

Both beliefs required for recall-based planning became better calibrated with task experience (Fig. 5B). From the first to the second half of the six decision-task sessions, recall-confidence bias magnitude (*z* = 3.6, *p* < .001) and transition-belief bias magnitude (*z* = 4.5, *p* < .001) decreased, while recall-calibration reliability (*z* = −2.8, *p* = .005) and transition-calibration reliability (*z* = −5.0, *p* < .001) increased. This indicates that recall confidence was calibrated by postdecisional feedback, and transition beliefs by incremental learning.

We next asked whether individual differences in belief calibration explained variation in model-based control. Participants with higher recall-calibration reliability showed greater model-based weights (Fig. 5C; *ρ* = .52, *p* = .001). A similar relationship was observed for transition-calibration reliability (*ρ* = .40, *p* = .014). These results suggest that reliance on model-based control depends on how reliably both beliefs are calibrated.

### Recall confidence flexibly shifts trial-wise reliance on model-based control

The model-based weight provides a participant-level estimate of overall reliance on model-based versus model-free values. However, memory-guided planning should also vary from trial to trial as cue strength and goal demands change. To capture these dynamics, we derived a trial-wise strategy index (*υ*_*t*_). On each trial, we computed the choice probabilities of the hybrid policy (*π* in Fig. 3A) and the policies driven by model-based and model-free values alone. We measured how far the hybrid policy diverged from each of the other two using Kullback–Leibler divergence and defined *υ*_*t*_ by normalizing the difference between the two divergences (Fig. 6A). Positive values indicate that the hybrid policy was closer to the model-based than the model-free policy. Because the hybrid policy is the one that generates choices, its proximity to each policy indicates which value system dominated the choice on that trial.

**Fig. 6.**
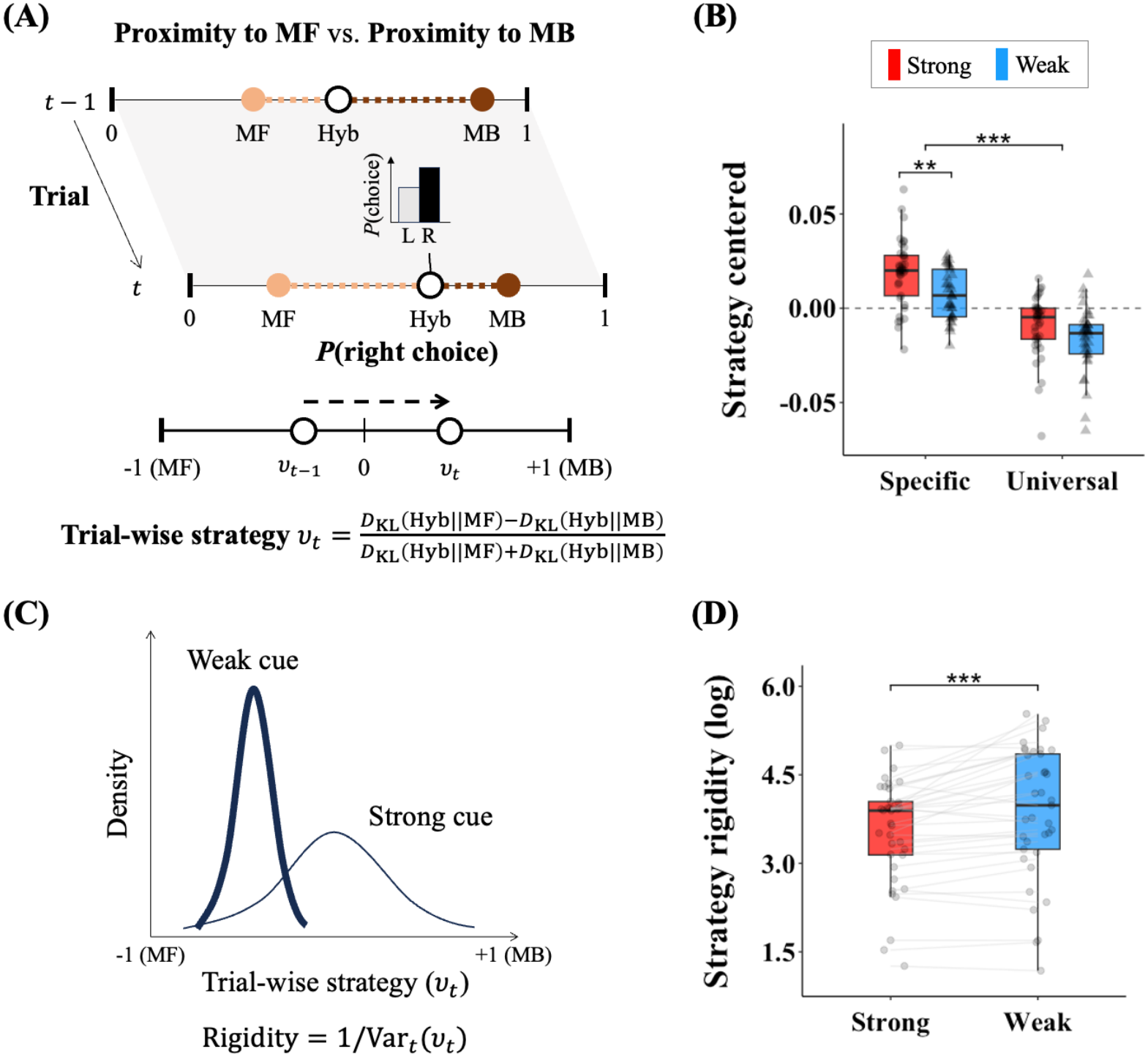
Cue strength and trial-wise strategy control. **(A)** Definition of the trial-wise strategy index. On each trial, the hybrid (Hyb) policy was compared with the model-free (MF) and model-based (MB) policies using Kullback–Leibler divergence (*D*_KL_). Because each policy is specified by the probability of choosing the right option in the two-option choice task, all three policies can be placed on a single axis (MF, light brown; MB, dark brown; Hyb, white). Dotted lines indicate the divergence between the hybrid policy and each of the other two. Successive trials are shown from top to bottom. The bar plot at trial *t* illustrates an example of the hybrid policy distribution over the two actions. The normalized difference between the two divergences gives the trial-wise strategy index (*υ*_*t*_), ranging from −1 (fully biased toward MF) to +1 (toward MB). The lower axis shows *υ*_*t*_ on the two trials, and the dashed arrow shows its change across trials. **(B)** Strategy (mean *υ*_*t*_) across cue and goal conditions. Values were centered within subject for visualization. The dashed line marks each participant’s own average strategy. Brackets are as in Fig. 2B. **(C)** Hypothesized difference in trial-wise strategy variation between strong and weak cues. Curves depict the expected distribution of *υ*_*t*_ while the rightward shift under strong cues reflects the cue strength effect shown in panel (B). Strategy rigidity was defined as the inverse variance of trial-wise strategy. **(D)** Strategy rigidity for strong (red) and weak cues (blue), shown on a log scale. In box plots, points and gray lines denote individual participants and paired observations, respectively. * *p* < .05, ** *p* < .01, and *** *p* < .001.

The within-subject average of this index corresponded closely to the model-based weight (*ρ* = .97, *p* < .001). Thus, the index resolves trial-wise variation while preserving each participant’s overall balance. Trial-wise strategy revealed main effects of cue strength (*F*(1,36) = 13.0, *p* < .001) and goal type (*F*(1,36) = 43.3, *p* < .001; Fig. 6B). Strong cues shifted strategy toward model-based control relative to weak cues, especially under specific goals (*p*_specific_ = .001, *p*_universal_ = .08).

We next asked whether cue strength also altered how much strategy varied across trials. Under weak cues, recall confidence is less likely to reach the gating threshold. Thus, memory changes model-based values less often, and strategy should vary less across trials (Fig. 6C). As predicted, strategy rigidity, defined as the inverse variance of the trial-wise strategy index, was higher for weak than strong cues (*t* = −3.8, *p* < .001; Fig. 6D), indicating less flexible strategy adjustment when recall confidence was low.

### Neurocomputational mechanisms underlying metamemory-guided planning

We next examined whether the processes of metamemory-guided planning were represented in the brain during recall-based decision-making (Fig. 7A). For each process, we tested parametric modulation by its corresponding behavior (Fig. 7B). During recall-confidence judgments, longer response times were associated with bilateral parahippocampal gyrus (PHG) activity. This implicates the PHG in confidence monitoring during episodic recall. To quantify how memory admitted through the gate altered planning, we derived recall-induced value change (*ΔQ*_recall_; Fig. 7A, bottom). On each trial, *ΔQ*_recall_ was computed as the distance between the model-based action values based on the reward table selected by the gate and the memory-free values based on the standard table alone. Thus, *ΔQ*_recall_ is zero when memory is not accessed and increases with how much the recalled bonus reshapes action values. *ΔQ*_recall_ was associated with bilateral IFG activity. This supports our hypothesis that the IFG encodes how admitted memory changes action values.

**Fig. 7.**
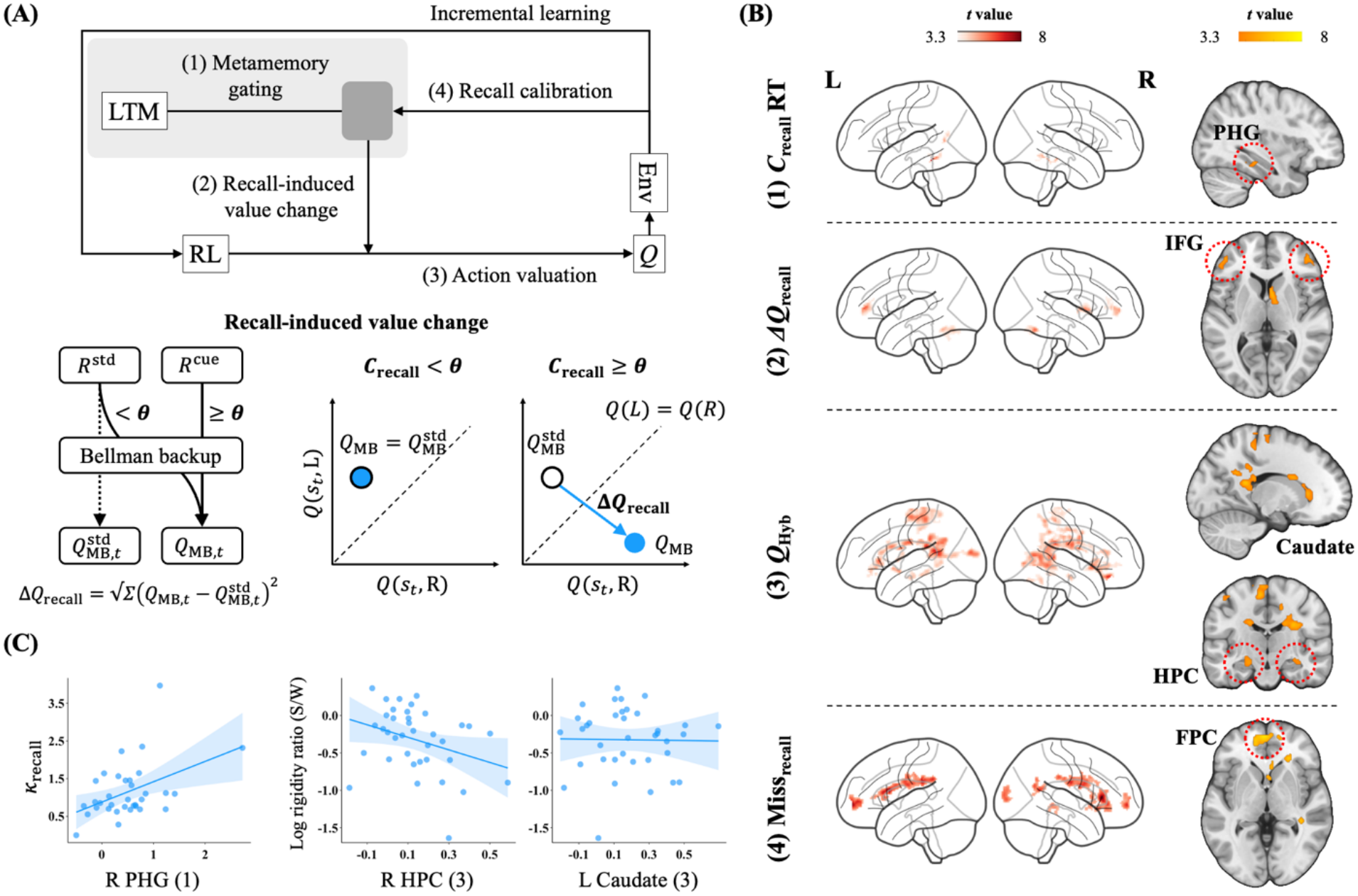
Distinct brain regions encode the processes of metamemory-guided planning. **(A) Top**: Schematic of memory-guided decision-making. Numbers denote the four main mechanisms tested in panel B: (1) metamemory gating of access to long-term memory (LTM), (2) recall-induced change of action values, (3) action valuation integrating recall-based and RL-based values, and (4) recall calibration based on environmental feedback. Incremental learning, not specific to memory, is not numbered here and is presented in Table S2. **Bottom left**: Definition of recall-induced value change (*ΔQ*_recall_). Model-based action values (*Q*_MB,*t*_) are computed by Bellman backup from the reward table selected by the confidence gate (*R*^cue^ if *C*_recall_ ≥ *θ*, otherwise *R*^std^; bold arrows). Memory-free values (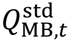dotted arrow) are computed from *R*^std^ on every trial. Recall-induced value change is the Euclidean distance between the two action value vectors at the current state. **Bottom right**: Recall-induced value change in the plane of action values for left and right choices. Dashed diagonal lines denote equal action values. White and blue circles denote 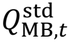 and *Q*_MB,*t*_, respectively. The two vectors coincide when *C*_recall_ < *θ* and diverge (blue arrow) when *C*_recall_ ≥ *θ*. In this example, the value change shifts the preferred action from left to right. **(B)** Parametric modulation by the signal corresponding to each mechanism in panel A: (1) recall-confidence response time (*C*_recall_ RT), (2) *ΔQ*_recall_, (3) integrated action values (*Q*_Hyb_), and (4) recall misses. While glass brain maps show whole-brain activations at uncorrected *p* < .001, anatomical maps highlight the main regions that survived family-wise error correction. Red and yellow scales denote positive *t*-values in glass brain and anatomical maps, respectively. Red dashed circles indicate seed regions selected for psychophysiological interaction analyses. **(C)** Subject-level neural correlations with metamemory-guided planning. Numbers in parentheses indicate the signal in panel B from which regional activity (*β*) was extracted. Right PHG activity for *C*_recall_ RT is plotted against recall-calibration reliability (*κ*_recall_), and right HPC and left caudate activity for *Q*_Hyb_ are plotted against the log rigidity ratio between strong (*S*) and weak (*W*) cues. Negative ratios indicate lower rigidity for strong than weak cues. Lines and shaded areas denote linear fits and 95% confidence intervals, respectively.

The remaining processes concerned valuation, recall calibration, and incremental learning. Integrated action values (*Q*_Hyb_) were represented in regions including the caudate and bilateral hippocampus (HPC). Recall misses (Miss_recall_; *H*_*t*_ = 0) engaged left frontopolar cortex (FPC), besides caudate activity. Incremental learning was tested with state and reward prediction errors, which update transition beliefs and model-free values, respectively. These errors commonly engaged a frontoparietal network including bilateral intraparietal sulcus (IPS; see Table S2).

To link these neural signals to individual differences in behavior, we correlated subject-level neural responses with belief calibration and strategy-control measures (Fig. 7C). Right PHG activity for recall-confidence response time (*C*_recall_ RT) was associated with higher recall-calibration reliability (*ρ* = .37, *p* = .03) and a greater model-based weight (*ρ* = .38, *p* = .02). Participants with greater right HPC activity for *Q*_Hyb_ showed lower strategy rigidity under strong relative to weak cues (log rigidity ratio; *ρ* = −.37, *p* = .02). In contrast, this association was not observed in the left caudate (*ρ* = −.07, *p* = .69). Although both the caudate and hippocampus encoded integrated action values, this dissociation suggests that hippocampal valuation signals were linked to metamemory-guided planning rather than simply reflecting a general RL valuation.

We finally examined how these regions interacted as recall support varied. Using cue strength as a manipulation of recall support, we tested psychophysiological interactions seeded from regions identified in the parametric modulations (Fig. 8A). When recall support was reduced from strong to weak cues, the IFG showed increased coupling with the right IPS and decreased coupling with the left HPC (Fig. 8B, top). In line with our hypothesis, weaker recall support shifted IFG coupling away from episodic valuation in the HPC toward incremental learning in the IPS. Under weak relative to strong cues, the FPC showed increased coupling with the PHG (Fig. 8B, bottom). This coupling links recall outcomes with confidence monitoring as required for calibrating recall confidence. The FPC also showed increased coupling with the caudate, which may reflect a shift toward incremental valuation as recall weakened. Detailed connectivity results are reported in Table S3. Together, these activation and connectivity results identify a circuit through which recall confidence can shape the routing of valuation between memory and learning and the calibration of recall confidence (Fig. 8C).

**Fig. 8.**
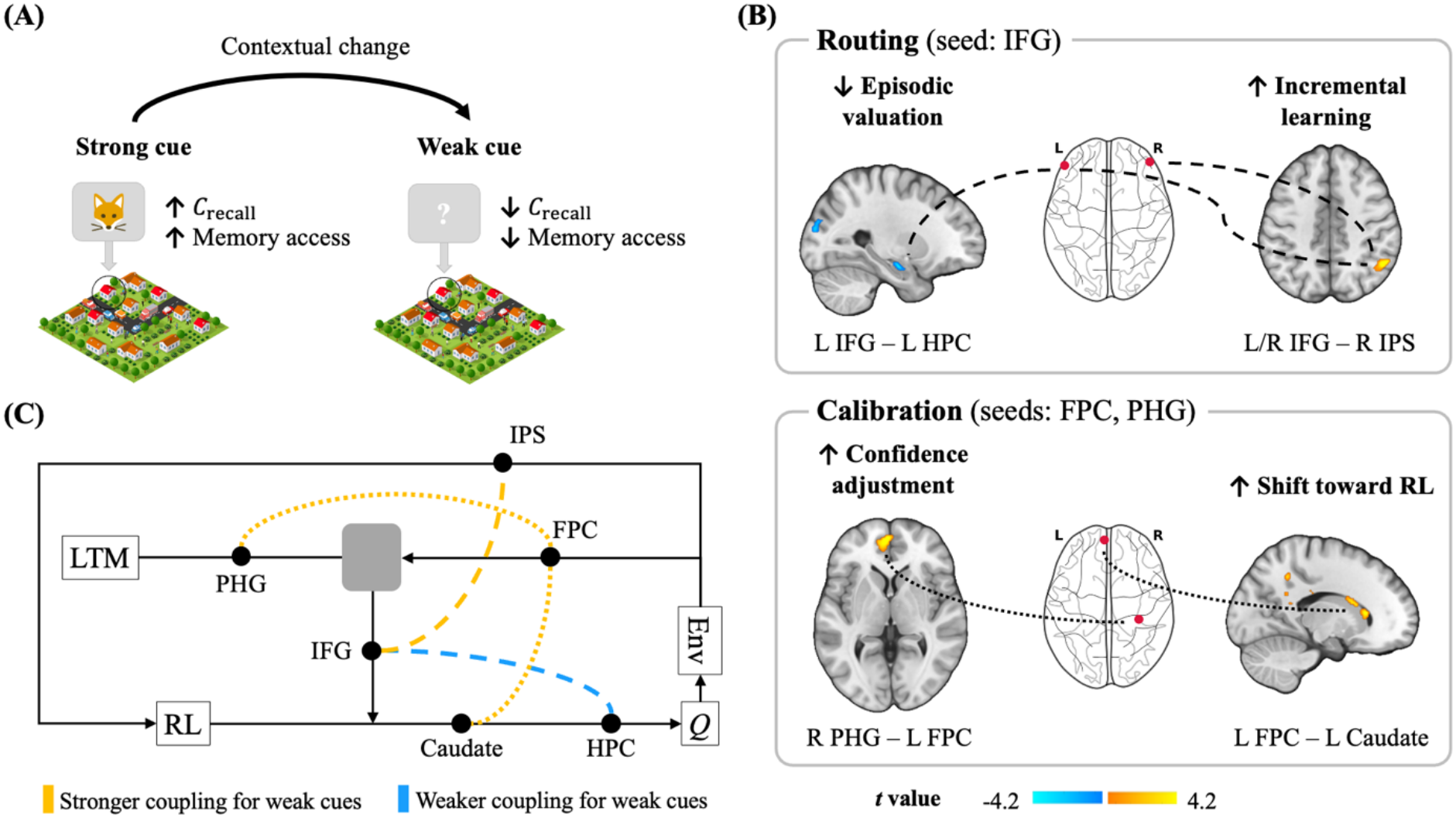
Reduced recall support reorganizes coupling for routing and calibration. **(A)** Contextual change in psychophysiological interaction (PPI). The curved arrow denotes the psychological context of the PPI, a change from strong to weak cues. This contextual change induces lower recall confidence and less frequent memory access through the confidence gate. All couplings in panels B and C reflect the contrast of weak vs. strong cues. **(B)** Cue-dependent coupling from PPI analyses, shown for routing couplings seeded from the IFG (top) and calibration couplings seeded from the PHG and FPC (bottom). Each map shows the target cluster whose coupling with the seed changed for weak cues. Center glass brains mark the seed regions (red dots) and their connections to the target clusters. Labels above the maps give the interpretation of each coupling change (Fig. 7B and Table S2). Up and down arrows indicate increased and decreased coupling for weak cues, respectively. Blue-to-yellow scale denotes negative-to-positive *t* values. **(C)** Summary of cue-dependent coupling on the circuit. Dashed and dotted lines denote routing and calibration couplings, respectively. Yellow and blue lines denote stronger and weaker coupling for weak cues.

### Symptom-related variation in memory-guided planning

Based on transdiagnostic accounts of metacognitive impairment,^29^ we explored whether subclinical symptom variation was associated with individual differences in belief calibration and strategy control (Fig. S7). Higher self-reported anxiety, depressive, and obsessive-compulsive symptoms were associated with lower recall confidence (*ρ* = −.34 to −.50, *p*s < .05), greater recall-confidence bias magnitude (*ρ* = .44 to .56, *p*s < .01), and lower recall-calibration reliability (*ρ* = −.43 to −.51, *p*s < .01), but not with transition-belief indices. For strategy control, only obsessive-compulsive symptoms showed significant associations. These symptoms were correlated with greater reliance on model-free control (*ρ* = −.37, *p* = .02) and a larger strategy difference between strong and weak cues (*ρ* = .36, *p* = .03). No symptom was associated with strategy rigidity or its cue effect.

## Discussion

Episodic recall can either improve or worsen a plan depending on the confidence in its accuracy. However, how the brain judges whether recalled memories should be admitted into value computation is unclear. Our neurocomputational model demonstrates that metamemory serves this role. Memory entered model-based planning when recall confidence crossed a threshold. This access was withdrawn after an overconfident recall failure. Although recall confidence gates memory access, the extent to which planning relies on accessed memories depends on how well both recall confidence and transition beliefs are calibrated. The brain implements these computations through prefrontal–medial temporal circuits. The ventrolateral prefrontal cortex (vlPFC) tracked how much admitted memory changed action values. It also shifted its coupling from episodic valuation in the hippocampus toward incremental learning in the intraparietal sulcus as recall confidence decreased. Meanwhile, parahippocampal–frontopolar coupling was engaged in calibrating recall confidence.

In MMRL, a retrieved memory informs planning when it is judged reliable enough to use. Prior computational models have framed memory access as a prioritization problem, in which experiences are retrieved by their contextual similarity, expected utility, or goal relevance.^3–5^ These models specify which memories should be retrieved but implicitly assume that retrieved content is accurate. Because memories are imperfectly retrieved, retrieval alone does not determine whether recalled content should inform valuation during planning. Grounded in Bayesian theories of metamemory,^7–9^ we added two metamemory modules to a hybrid model-based/model-free RL architecture. The gating module admits cue-specific memory into model-based valuation when prospective recall confidence reaches a threshold. Thus, how memory enters valuation is regulated by a subjective estimate of its reliability rather than by its relevance alone. Because recalled memory can change action values only after passing this gate, the recall-induced value change reflects both whether a retrieved memory was trusted enough to enter valuation and how strongly it changed the policy. Access granted by the gate is not fixed. The revision module withdraws this access after an overconfident recall failure. Our findings that both modules were required to reproduce human choices suggest that planning draws on memory through evaluation of recalled content both before and after its use.

Gating memory access by recall confidence benefits planning when this belief tracks memory accuracy. Miscalibrated confidence may admit inaccurate memories into decisions or withhold accurate ones. Memory-guided planning also requires well-calibrated transition beliefs to simulate recalled trajectories. We quantified the calibration reliability of each belief as how consistently it stayed close to its ground truth across trials. Participants with higher calibration reliability for both beliefs relied more on model-based control. Because transition beliefs are central to model-based control, the association of their calibration reliability with this reliance is consistent with prior work showing that control is allocated between competing learning systems by the relative reliability of their predictions.^25,26,30^ By contrast, recall confidence indexes beliefs about memory, a source distinct from those learned predictions. Its association with model-based control suggests that control allocation tracks not only the reliability of learned predictions but also that of episodic memories available to planning.

MMRL treats confidence-gated recall as two processes: gating memory access and converting admitted memory into action values. Model-based fMRI results showed that these processes are carried out by distinct neural substrates. The parahippocampal gyrus was engaged during recall-confidence judgments, suggesting that it regulates memory access at the meta-level. By contrast, recall-induced value change was encoded in the vlPFC. Beyond hippocampal retrieval,^31^ the vlPFC controls post-retrieval selection among active memory representations.^23,24^ Our findings suggest that this selection extends to valuation, in which the vlPFC translates goal-relevant memories admitted by confidence into changes in action values.

The vlPFC also determines whether episodic memory or learning should guide planning. As recall weakened, its coupling with the hippocampus decreased while its coupling with the intraparietal sulcus increased. The two regions support valuation from different sources. Whereas the intraparietal sulcus accumulates evidence for incremental learning,^32^ the hippocampus constructs value from retrieved memories during planning.^18–20,33,34^ This hippocampal valuation also supports more flexible strategy control when recall confidence is high. Thus, the shift in vlPFC coupling suggests that this prefrontal region reorients valuation from episodic memory toward incremental learning as memory becomes less reliable. Prior work has shown that the vlPFC allocates control between learning systems according to the reliability of their predictions.^25,26^ We suggest that a similar allocation operates between episodic memory and incremental learning, but one governed by the reliability of memory.

The revision module in MMRL withdraws memory access after an overconfident recall miss. Such a miss also signals that recall confidence needs to be lowered to track recall accuracy more closely. Our results show that another prefrontal–medial temporal circuit participates in this adjustment. The frontopolar cortex encoded recall misses, which is consistent with its role in retrospective monitoring of outcomes.^27,28^ On the other hand, the parahippocampal gyrus judges memory confidence.^21,22^ When weak cues lowered recall confidence, frontopolar–parahippocampal coupling increased. Moreover, greater parahippocampal activity accompanied more reliable calibration of recall confidence. Together, these findings suggest that this circuit may support the calibration of confidence in response to recall outcomes.

A bias toward model-free control is a common marker across compulsive and impulsive disorders.^26,30,35,36^ This bias can be attributed to avoiding uncertain model-based control.^26^ Our task and computational model offer another angle on this bias. Since recall confidence regulated reliance on model-based control, a model-free bias could also be traced to lower tolerance for unreliable memory during planning. Participants with higher subclinical obsessive-compulsive symptoms fell back more toward model-free control when weak cues lowered recall confidence. Although this needs confirmation in clinical populations, our paradigm may help identify psychiatric conditions in which impaired memory-guided planning underlies maladaptive control. There were several limitations. First, our neurocircuit evidence is correlational. Because psychophysiological interactions index condition-dependent coupling, establishing directionality in the proposed routing and calibration mechanisms will require causal manipulation. Second, the model implemented memory gating as a threshold on recall confidence for simplicity. Although this outperformed the alternatives we tested, continuous-weighting models should be considered to test whether the gating function is instead graded. Third, memory was implemented as a single cue-trajectory association. It remains to be tested whether the framework generalizes to richer and more naturalistic forms of episodic memory. Fourth, although encoding and retrieval were separated across days, memory is unlikely to remain static during retrieval. Our model focused on confidence-based control of memory access rather than changes in the content it accesses. Future work may incorporate ongoing memory updating and its contribution to hippocampal valuation.

In conclusion, we demonstrate that metamemory controls the entry of episodic memory into model-based valuation. Calibrated recall confidence admitted memory into valuation, and overconfident recall failures revised this access. Planning relied on this model-based control to the extent that the underlying beliefs were reliably calibrated. Whereas the parahippocampal gyrus regulated memory access at the meta-level, the vlPFC determined how much valuation drew on admitted memory. It translated admitted memory into action values and routed valuation between memory and learning by serving as a hub between the hippocampus and the intraparietal sulcus. Weaker recall engaged parahippocampal–frontopolar coupling to calibrate recall confidence. By casting recall confidence as a calibrated control signal, this work provides a neurocomputational account of how the brain decides when its own memories can guide future action.

## Methods and Materials

### Participants

Forty healthy volunteers aged 20 to 39 years participated in the study. Three participants who did not complete the 2-day sessions were excluded, leaving a total of 37 participants for analysis (mean age = 25.9 ± 4.4 years, 20 females, 3 left-handed, education = 15.8 ± 2.0 years). Exclusion criteria included a history of psychiatric or neurological disorders, a history of substance abuse, and MRI contraindications (e.g., claustrophobia, metallic implants). All participants provided written informed consent. The study protocol was approved by the Institutional Review Board of the Korea Advanced Institute of Science and Technology (KH2023-045).

### Procedure

The experiment comprised two sessions conducted on two separate days: an encoding session (Day 1) and a decision session (Day 2). Candidates who passed an online screening were invited to the laboratory. After receiving study instructions, participants completed one session of a two-step decision task and two sessions of an associative encoding task, which were designed for participants to learn transition relations and cue-trajectory associations, respectively, in a decision tree of the two-step task. Following each session of the encoding task, participants completed a memory test. Day 1 concluded with self-report questionnaires.

On Day 2, participants completed one session of the encoding task along with the memory test. This refresher session was used to reinstate memory and verify that memory performance was comparable across days. Participants performed two practice sessions of the cued-recall decision task outside the scanner to confirm understanding of the task rules, followed by task-based fMRI. MRI acquisition consisted of a T1-weighted anatomical scan and four fMRI runs during the decision task.

### Behavioral tasks

To examine whether memory recall can drive model-based planning, we developed a novel cued-recall two-step decision task. To establish the long-term memories required for recall during decision-making, participants first learned the structure of the decision tree and encoded cue-trajectory associations on the day prior to the decision task.

#### Standard two-step decision task

The standard two-step decision task served as a practice task to familiarize participants with the transition structure of the decision tree (Fig. S1A), which was shared by the associative encoding task and cued-recall two-step decision task. On each trial, participants made two sequential choices (first and second steps) and received a reward, allowing them to learn action-outcome associations with a rare-transition probability of 30%. Participants could infer the probabilistic transitions, learning the standard trajectory within the decision tree (e.g., right choice at the first step, followed by right choice at the second step after a common transition) across 90 trials.

This decision tree, including the placement of coin feedback, was selected to facilitate goal-directed decisions in the cued-recall decision task. On each trial, a coin collection box served as the current goal. The goal type was manipulated by the box color. Under specific goals, the box color (yellow, red, or blue) determined the target coin color, such that reward delivery depended on whether the coin color matched the box. Under the universal goal, a white box indicated that reward could be obtained regardless of coin color. Changing box color across trials induced participants to actively adapt to the current goal by planning with the transition structure (i.e., model-based RL) whereas the universal goal allowed temporal difference learning (i.e., model-free RL).^25,26^ In the standard task, coin color was visually presented, but no goal-type condition was included. Thus, coin color was irrelevant for learning.

#### Associative encoding task

The associative encoding task established long-term memories that were later recalled and used in the cued-recall decision task. During encoding, participants learned associations between animal cues and choice/transition trajectories within the previously learned decision tree (Fig. S1B). Transitions were deterministic such that the correct sequence of choices always led to a cue-specific bonus state, minimizing uncertainty during encoding. Across six trials per cue, participants identified the correct two-step choice sequence and memorized the bonus trajectory (i.e., the sequence of visited states across steps).

Nine animal cues were paired with nine bonus trajectories that differed from the standard trajectory (Fig. S2). To ensure this difference, each bonus trajectory was assigned a target coin color that differed from the original coin color on the trajectory. Target coin colors were counterbalanced across the nine trajectories to be evenly distributed across the specific goal colors. At retrieval, memory cues were presented as either strong or weak to manipulate memory support. In the strong cue condition, the animal was presented together with its home location. In the weak cue condition, only the home location was presented, requiring participants to infer the animal identity from the location and subsequently recall the corresponding bonus trajectory. Responses were self-paced. Following the second choice, reward feedback was presented for 3 s. The encoding task comprised three sessions, each consisting of 54 trials.

Following each encoding session, participants completed a memory test that assessed recall accuracy and recall confidence separately for the strong and weak cues. On each test trial, a memory cue was presented in the same format as during encoding (strong: animal with home location; weak: home location only). Participants were asked to recall the state-choice sequence corresponding to the bonus trajectory for each cue. They reported confidence in their recall on a 0 to 10 scale (self-paced). Recall accuracy was scored as whether the recalled sequence matched the bonus trajectory.

#### Cued-recall two-step decision task

The cued-recall two-step decision task was designed to assess memory-guided planning by requiring participants to recall a bonus trajectory within the previously learned decision tree. Reaching the bonus trajectory of the current memory cue yielded an additional bonus (+5) on top of the coin value, thereby incentivizing memory-guided planning. As described above, the goal type condition (specific or universal goal) modulated the extent to which participants favored the model-based over the model-free strategy. The task retained the probabilistic transition structure, in which participants maximized reward accumulation through arbitration between the two strategies.^25,26^ Additionally, a memory cue was presented at the initial state on each trial, providing a hint about the bonus trajectory for the current context (Fig. 1C). Participants could choose to follow the bonus trajectory to obtain the bonus or instead pursue the standard trajectory, which had the highest expected value in the absence of the bonus.

Each bonus trajectory was held constant for two consecutive trials. Recall confidence was reported on the first trial of each pair. The first trial in the pair (*C*-gated recall trial) was used to assess how prospective recall confidence influenced model-based planning. The second trial (change-of-mind trial) was designed to assess revision of memory access as a function of whether recall was successful on the preceding trial. Cue strength was manipulated by the amount of information provided. Full cue information (i.e., animal identity together with its home location) was presented in the strong cue condition, whereas partial cue information (i.e., only the home location) was presented in the weak cue condition, requiring participants to infer the animal identity.

On odd-numbered trials, participants reported prospective confidence in recall before making the first-step choice (self-paced). On every trial, after completing the two choices, they predicted the likely outcome (*O*_predict_ = coin plus bonus [2], coin only [1], or no reward [0]) and reported confidence in this outcome prediction. Confidence ratings were provided on a 0 to 10 scale (self-paced). Each choice step was limited to 4 s, and the reward step (Step *R*) was presented for 3 s. The inter-trial interval was jittered uniformly between 1 and 4 s, while the inter-step fixation interval was jittered uniformly between 1 and 2 s. The timing of the task is summarized in Fig. S3. Participants completed six sessions, including two practice sessions outside the scanner and four sessions during fMRI. Each session comprised 54 trials in four blocks representing the factorial combinations of cue strength (strong/weak) and goal type (specific/universal).

### Computational model

The MMRL model was developed to account for cued-recall decision-making behavior. The model retains the conventional hybrid RL architecture, which combines a model-based (MB) agent and a model-free (MF) learner to capture flexible adaptation, but extends it with metamemory modules (Fig. 3A). The MB planner accesses cue-associated reward information required for memory-guided planning. This access is gated by trial-wise recall confidence relative to an individually fitted threshold. This allows the model to explain when decisions are guided by recalled cue-trajectory knowledge versus when behavior is driven by standard RL mechanisms.

#### Metamemory-gated forward planning

The MB agent learned the state-transition model *T* from experience using a state prediction error δ_*T*_.^1^ For an observed transition,

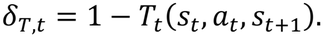

The transition probability of the observed next state (*s*_*t*+1_) was increased while the remaining transition probabilities were downscaled to preserve 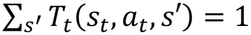:

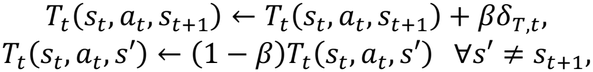

where *β* is the transition learning rate and *s′* denotes a possible next state. Given the updated *T*, the agent planned ahead by projecting each candidate action into its probabilistic next state and evaluating expected future value. The action values were computed via backward induction over the decision tree using Bellman backups:

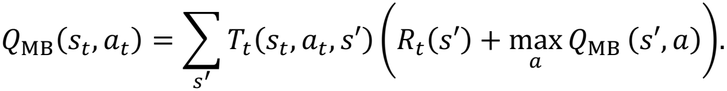

Because rewards occurred only at the terminal step, *R*_*t*_(*s*′) = 0 at the first step. At the second step, the transition type *z* determined which terminal state was reached from the second-step state and action (*s*_2_, *a*_2_), so the terminal reward *R*_*t*_(*s*′) is the corresponding reward table entry *R*_*t*_(*s*_2_, *a*_2_, *z*).

Terminal rewards *R*_*t*_(·) were implemented as a lookup table over the 16 second-step trajectories defined by state *s*_2_ ∈ {2, 3, 4, 5}, action *a*_2_ ∈ {*L, R*}, and transition type *z* ∈ {*common, rare*} . Let *R*^std^(*s*_2_, *a*_2_, *z*) denote the standard reward for each trajectory, and let col(*s*_2_, *a*_2_, *z*) denote the coin color associated with that trajectory. For trial *t*, with goal type condition *g*(*t*) (universal or specific with box color *b*(*t*) ∈ {Y, R, B}) and cue *k*(*t*) ∈ {1, …, 9}, the cue-dependent reward table was:

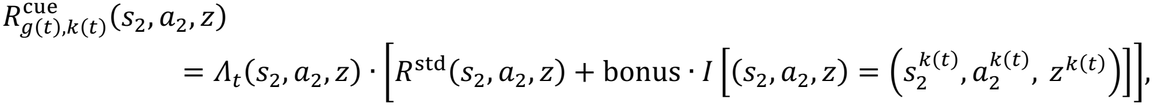

where the goal-dependent filter *Λ*_*t*_ is

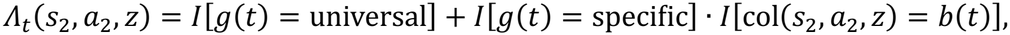

and 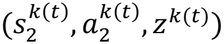 denotes the bonus trajectory of cue *k*. The standard reward table 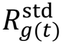 is obtained by omitting the bonus term (+5).

Metamemory was implemented by gating access to the cue-dependent reward tables across paired trials in which the same cue was presented on two consecutive trials (i.e., a *C*-gated recall trial *t*_1_ followed by a change-of-mind trial *t*_2_ = *t*_1_ + 1). Trial-wise recall confidence *C*_recall,*t*_ was taken from participants’ reports and rescaled to [0,1] for model fitting and bias computation. On the *C*-gated recall trial, the reward table 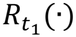 used for planning on trial *t*_1_ was selected based on whether 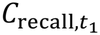 reached a recall confidence threshold *θ* (Fig. 3B):

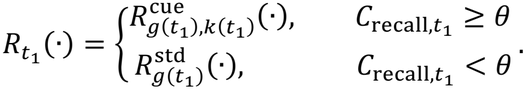

On the change-of-mind trial, confidence gating was not applied as no confidence report was collected on *t*_2_ . Instead, reward table selection on this trial depended on the outcome of the preceding *C*-gated recall on *t*_1_. We defined a recall hit indicator *H*_*t*_, which was 1 if the bonus trajectory was followed across both steps and 0 otherwise. *H*_*t*_ was scored on the choice sequence, excluding reward delivery to avoid confounding by probabilistic transitions at the reward step. Therefore, a correctly recalled trajectory that lost the bonus through an incompatible transition still counted as a hit. Using this indicator, we defined a memory access indicator 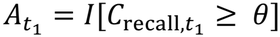 and an overconfident miss indicator

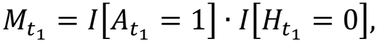

which marks trials on which the planner was confident enough to access the cue-dependent reward table but failed to follow the bonus trajectory. The reward table on *t*_2_ was then:

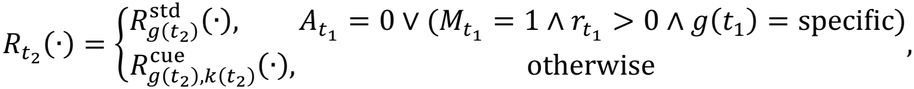

where *r*_*t*_ is the reward obtained at trial *t*. Thus, the model reverted to the standard reward table on *t*_2_ (postdecisional revision) when it accessed the cue-dependent table on *t*_1_, failed to follow the bonus trajectory 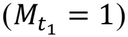, and nonetheless secured a standard reward under a specific goal. Otherwise, the access to the cue-dependent reward table continued at *t*_2_ (Fig. 3B). Because a specific goal requires an additional color match to obtain the reward, securing the standard reward after a failed recall indicates that a safe alternative was already available at the current *s*_2_. Thus, the planner abandoned bonus-guided planning on *t*_2_.

After reward table selection, we quantified the degree to which recall altered *Q*_MB_ at the current state. For each step, we computed two sets of *Q*_MB_ using the same *T*_*t*_: *Q*_MB,*t*_(*s, a*) based on the selected reward table, and a memory-free 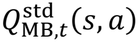 based on the standard reward table. Recall-induced value change (Δ*Q*_recall,*t*_(*s*_*t*_)) was defined as the Euclidean distance between these two action value vectors at the current state:

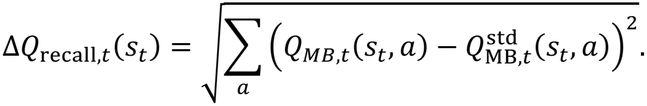

Because the two reward tables coincide whenever the standard table is selected, Δ*Q*_recall,*t*_ = 0 on these trials.

#### Hybrid action selection with an MF learner

To capture behavioral flexibility beyond metamemory-guided planning, we included a cue-indexed MF learner and combined values from both learners for action selection. The MF agent learned cached action values via cue-indexed Q-learning with learning rate *α* and reward prediction error δ_TD_:

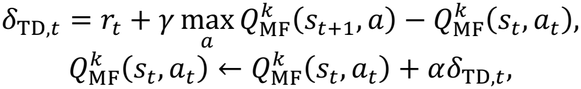

where values are stored separately for each cue *k*. The discount factor *γ* was fixed to 1 in a finite two-step horizon. In the two-step task, the second-step update used reward outcome *r*_*t*_, whereas the first-step update used the value backup. MB and MF values were integrated using a model-based weight *ω*:

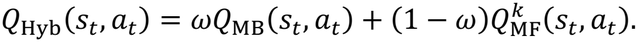

*ω* was held constant across trials. Choices *a*′ were generated via a softmax function with inverse temperature τ and a perseveration term ε, which defines the hybrid policy (*π* in Fig. 3A):

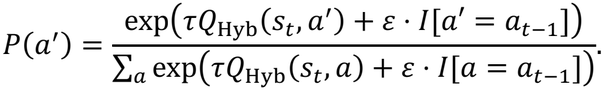

### Model fitting and comparison

Models were fit to individual participants’ choice data across six sessions using maximum likelihood estimation. For each model, parameters were estimated by minimizing the negative log-likelihood, summed over all trials and both choice steps: − ∑_*t*_ log *P*(*a*_*t*_|parameters), where *P*(*a*_*t*_|parameters) denotes the softmax probability of the observed action given model parameters. Optimization was performed in a bounded parameter space using the Nelder-Mead simplex algorithm with 10 random seeds per participant.

Model selection was based on the Bayesian Information Criterion (BIC), computed using the total number of choices across both steps as the sample size. We compared the MMRL model against 10 alternatives spanning three model families: (i) MF temporal difference learners (shared vs. cue-indexed value caching), (ii) MB planners varying in memory access (memory-free, ungated, and confidence-gated access variants) and in postdecisional revision, and (iii) hybrid models combining MB planning and MF learning. The winning model was selected as the model with the lowest mean BIC across participants. Candidate models were compared by paired *t*-tests on participant-wise BIC (see Supplementary Methods and Table S1 for full model definitions).

### Recovery of models and parameters

Model recovery assessed whether behavior generated by a given model was best explained by that same model. Because our conclusions concern the metamemory modules rather than the overall architecture, recovery was performed within the four hybrid models (M8–M11; see Table S1), which share an architecture and differ only in memory access and postdecisional revision. For each generative model, we fit the model to each participant’s empirical data using 10 random seeds, retained the best-fitting parameter set, and simulated 10 datasets per participant with the number of trials matched to the experiment. The memory cue sequence and the trial-wise recall confidence were held to the values each participant experienced and reported, respectively, so that simulated datasets differed only in the stochastic outcomes of choice and state transition. Each dataset was refit with all four models using 10 random seeds, and the lowest BIC across seeds was retained and then averaged across datasets within each participant. We constructed a confusion matrix with generative models in columns and recovered models in rows, in which each cell gives the proportion of participants best fit by the row model among data generated by the column model.

Parameter recovery assessed whether individual differences in parameter estimates were identifiable. We simulated 30 datasets per participant from MMRL using each participant’s best-fitting parameters, regenerating choices, state transitions, and rewards while holding the memory cue sequence and trial-wise recall confidence to the empirically observed values. Each dataset was refit with MMRL using the same procedure. Within each dataset, we computed Pearson correlations between generative and recovered values across participants, both for each parameter and between every pair of parameters. Correlations were averaged across the 30 datasets after Fisher-*z* transformation. We report this mean together with the range across datasets.

### Model check

To assess whether MMRL explained human behavior through the proposed metamemory mechanism, we conducted a model check based on the likelihood of the observed choices. Because a new cue was introduced on every odd trial, we examined likelihood changes across each cue switch from *t*_2_ (the change-of-mind trial) to *t*_1_ (the *C*-gated recall trial). For each trial, we computed the probability of the observed choice, 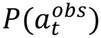, given by the softmax function with the fitted parameters. We constructed learning curves of 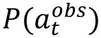 as a function of cue presentation number, separately for *t*_2_ and *t*_1_ and averaged across cues. The model performance was summarized by the AUC averaged across Steps 1 and 2. We compared AUC across trial type (*t*_2_ and *t*_1_) and absolute confidence bias (low and high).

Absolute confidence bias indexed how closely reported confidence matched recall hits for each cue. For each participant, the absolute bias of cue *k* was computed as the mean absolute difference between *C*_recall,*t*_ and *H*_*t*_ across the trials of cue *k* on which participants predicted coin plus bonus (*O*_predict_ = 2). Unlike the recall-confidence bias magnitude, which is the absolute value of the mean bias, this measure averages absolute differences. Cues were split into low- and high-bias groups at the within-subject mean. Finally, we compared these diagnostics between MMRL (M11) and the memory-free hybrid (M8) to evaluate whether confidence-gated access improved the model’s explanatory adequacy for observed behavior.

### Model simulation

To test whether the metamemory modules reproduce human choices, we simulated choices from the four model-based planners (M3, M4, M5, and M7; see Table S1), which share a forward planner and differ only in memory access and postdecisional revision. For each participant, each model generated choices using the participant’s best-fitting parameters. We held the cue sequence, goal condition, and trial-wise recall confidence to the values each participant experienced and reported. We simulated 10 datasets per participant and averaged choice proportions across datasets. For both human and simulated data, *C*-gated recall trials were grouped by whether *C*_recall_ reached the fitted *θ* of MMRL (above vs. below), and the proportion of bonus trajectory choices was computed. Change-of-mind trials were grouped by the recall outcome on the preceding *t*_1_ among trials with memory access (overconfident miss vs. hit), and the proportion of standard trajectory choices was computed.

### Belief calibration and strategy control metrics

#### Belief calibration

To assess belief calibration, we estimated the bias magnitude and the calibration reliability for both *C*_recall_ and *T* across trials. For each participant, both measures were derived from the bias distribution across trials.

The probability of a recall hit was assessed on trials in which participants predicted obtaining coin plus bonus (*O*_predict_ = 2) to restrict the evaluation to trials on which participants indicated an expectation to pursue the bonus trajectory. This probability, the trial-wise average of the recall hit indicator *E*(*H*_*t*_), serves as the ground truth toward which recall confidence is calibrated, analogous to the true transition probability *T*_true_ for transition beliefs (Fig. 5A). Trials with *O*_predict_ ≠ 2 were excluded from the evaluation of recall hits. Recall-confidence bias was computed as the deviation of reported confidence *C*_recall,*t*_ from *H*_*t*_:

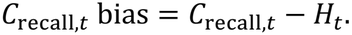

Transition-belief bias quantified errors in the MB transition belief *T*_*t*_(*s*_*t*_, *a*_*t*_, *s*_*t*+1_) relative to the true transition probability *T*_true_ (common or rare) from the task. For each trial *t*, the bias was:

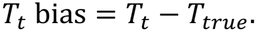

For each participant and each belief, we summarized the trial-wise bias distribution by its magnitude (i.e., the absolute mean bias) and calibration reliability. Calibration reliability *κ* was evaluated as the value at zero of a normal approximation to the bias distribution:

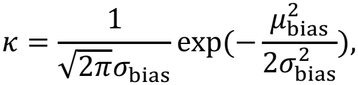

where *μ*_bias_ and *σ*_bias_ denote the mean and standard deviation of bias across trials for a given participant. This corresponds to the probability density at zero under 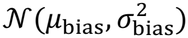, yielding higher values when biases are both small on average and tightly distributed.

#### Trial-wise strategy control

To characterize strategy control beyond the participant-level model-based weight *ω*, we derived a trial-wise index of whether the hybrid policy was closer to the MF or MB policy on a given trial. For each trial *t*, we computed the action probability distributions of the hybrid policy *P*_Hyb,*t*_(*a*), the MF policy *P*_MF,*t*_(*a*), and the MB policy *P*_MB,*t*_(*a*), where *a* ∈ {1, 2} denotes the available actions. The MB and MF policies were obtained by applying the same softmax function to *Q*_MB_ and 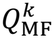, respectively. We computed the divergence of the hybrid policy from the MF and MB policies using the Kullback–Leibler (KL) divergence:

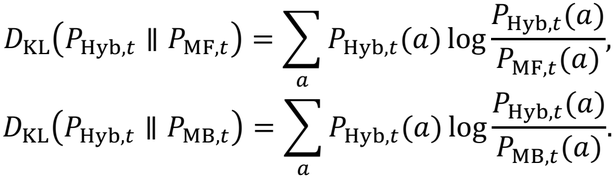

These divergence indices indicate whether the hybrid policy more closely resembled the MF or MB policy in terms of the action probability. We defined the trial-wise strategy index *υ*_*t*_ as the normalized difference between the two divergence indices:

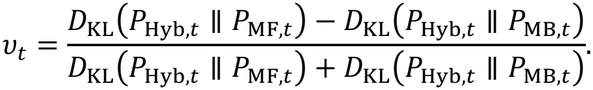

Positive *υ*_*t*_ indicates that the hybrid policy was closer to MB than MF on trial *t*, whereas negative values indicate the opposite. This trial-wise metric complements the model-based weight *ω*, which captures the overall balance between the two strategies.

We defined strategy as the participant’s mean of *υ*_*t*_ across trials. To assess how much strategy varied across trials, we defined strategy rigidity as the inverse variance of *υ*_*t*_. Higher rigidity indicates reduced variability in strategy across trials. Strategy and rigidity were computed separately for strong- and weak-cue trials. To quantify the cue effect on these two variables, we computed the strategy difference (Δstrategy; strong minus weak cues) and the log rigidity ratio (strong over weak cues). Positive Δstrategy indicates a shift toward model-free control when cues are weak, so larger values mean a stronger fallback to model-free control under weak recall support. A negative log rigidity ratio indicates lower rigidity (or higher flexibility) for strong than weak cues.

### Task-based functional MRI

Using a Siemens Vida 3T MRI scanner with a 64-channel head coil, we scanned four sessions of task-based fMRI using an echo-planar imaging (EPI) sequence (repetition/echo time = 1,000/26.8 ms, phase encoding direction = anterior-posterior, 2 mm isotropic voxel, 60 slices, multiband factor = 4) while participants simultaneously performed the decision task. To correct distortion in fMRI images, we acquired a pair of blip images. T1-weighted MRI data were acquired using an MPRAGE sequence (repetition/echo time = 2,400/2.2 ms, 0.8 mm isotropic voxel) for the purpose of brain segmentation and coregistration.

We preprocessed the neuroimaging data following the Human Connectome Project preprocessing pipeline.^37^ We extracted non-brain tissues using a FNIRT-based masking method after aligning T1-weighted images to the AC-PC line. To reduce magnetic susceptibility-induced distortion, the bias field of the structural images was corrected. To preprocess the functional images, we first realigned the fMRI time series for head motion correction using rigid body transformation to the first volume reference. The motion parameters were provided for nuisance regression in first-level analysis following the preprocessing step. Because EPI images are susceptible to the magnetic field inhomogeneity effect in a phase encoding direction, we corrected the EPI distortion using the pair of blip images with reversed phase encoding directions with FSL topup.^38^ We coregistered the distortion-corrected functional images to the T1-weighted images using the boundary-based registration method for fine tuning.^39^ Subsequently, we performed nonlinear warping to register the functional images to the standard MNI space with a 2 mm isotropic voxel dimension. Finally, we applied spatial smoothing with a full width at half maximum Gaussian kernel of 6 mm to improve the signal-to-noise ratio.

### Model-based fMRI analyses

We analyzed fMRI data using SPM12. To test effects of latent or observed behaviors, we constructed event-related general linear models (GLMs) with stick functions (duration = 0) convolved with the canonical hemodynamic response function. All GLMs disabled parametric modulator orthogonalization and included six motion parameters as nuisance regressors. To reduce scaling differences across sessions and participants, parametric modulators were z-scored across sessions and demeaned within session. This standardization minimizes distortions of first-level beta estimates due to between-session differences in mean/variance and improves comparability of participant-level effects at the group level.

GLM 1 modeled MMRL-derived action values. Regressors were time-locked to choice onsets at Steps 1 and 2 to capture *Q*_Hyb_. GLM 2 modeled prediction error signals, with regressors time-locked to the onsets of Step 2 and Step *R* to capture *δ*_TD_ and *δ*_*T*_. Common prediction error responses were tested at the group level using a conjunction analysis (*δ*_TD_ ∧ *δ*_*T*_). GLM 3 targeted metacognition and metamemory-based decision processes. Regressors included (1) onset of the confidence judgment in recall and outcome prediction, each parametrically modulated by its response time (*C*_recall_ RT and *C*_predict_ RT), (2) the onset of Steps 1 and 2 parametrically modulated by memory-related variables (*ΔQ*_recall_, *C*_recall_, and *C*_predict_), and (3) the Step *R* onset modulated by Miss_recall_ (i.e., *H*_*t*_ = 0). To isolate recall-related variance from reward, Miss_recall_ was entered as residuals after regressing out reward.

To test whether cue strength (weak vs. strong) modulated connectivity among regions involved in metamemory-guided planning, we performed psychophysiological interaction (PPI) analyses. Physiological time series were extracted from 5-mm radius spherical seeds (bilateral PHG, bilateral IFG, left FPC, and bilateral HPC), defined from regions encoding *C*_recall_ RT, *ΔQ*_recall_, Miss_recall_, and *Q*_Hyb_, respectively (Table S2). For each seed, the PPI GLM included the interaction term as the regressor of interest while controlling for the physiological and psychological terms.

### Self-report questionnaires

To assess subclinical symptoms of anxiety, depression, and obsession/compulsion, participants completed the Generalized Anxiety Disorder scale, the Zung Self-Rating Depression Scale, and the Obsessive-Compulsive Inventory-Revised.^40–42^

### Statistical analyses

For task effects on behavioral variables, we used a two-way repeated measures ANOVA with within-subject factors of goal type (specific, universal) and cue strength (strong, weak). Strategy rigidity was also compared between cue strengths using a paired *t*-test. Within-subject changes across sessions were tested using paired *t*-tests for the memory test and Wilcoxon signed-rank tests for the decision task. For the model check, AUC was compared using a two-way repeated measures ANOVA with within-subject factors of trial type (*t*_2_, *t*_1_) and absolute confidence bias (low, high). All ANOVAs were followed by post hoc paired *t*-tests within each level. For model simulation, choice proportions were compared between trial groups using paired *t*-tests, separately for human and each model’s simulated data.

For correlation analyses, we used Spearman’s rank correlations to assess (1) relationships between the model-based weight and calibration reliability metrics, as well as (2) associations between behavioral measures, neural activity/connectivity, and questionnaire scores.

For group-level fMRI analyses, whole-brain inference was defined using a cluster-forming peak-level threshold of *p* < .001 and cluster-level family-wise error correction of *p* < .05. Small-volume correction was applied for a priori regions in the hippocampus ([±22, −22, −16]) and parahippocampal gyrus ([34, −28, −14], [−28, −38, −14]) implicated in subjective recollection and metamemory using 10-mm radius spherical masks.^21,43^

## Data availability

The behavioral data are available upon request to the lead contact.

## Code availability

All custom code required to reproduce the results is available at <u>github.com/takwan/adapDM-metaM</u>. To support peer review, the code will also be made available through Code Ocean.

## Acknowledgements

This work was supported by the Institute of Information & Communications Technology Planning & Evaluation (IITP) grants funded by the Ministry of Science and ICT (RS-2026-25522672, Development of Unified Reasoning Technology Mimicking Human Cognition for Hierarchical Understanding and Unbounded Problem Solving; RS-2023-00233251, System3 reinforcement learning with high-level brain functions), the National Research Foundation of Korea grant funded by the Ministry of Science and ICT (RS-2024-00341805), and the LG Electronics-KAIST Digital Healthcare Research Center Grant funded by LG Electronics (G01220644). TK and QJMH were also supported by the National Institute for Health and Care Research University College London Hospitals Biomedical Research Centre (NIHR UCLH BRC).

We are grateful to the Applied Computational Psychiatry Lab members for detailed input on early versions of this manuscript.

## Competing interests

QJMH has obtained fees and options for consultancies for Aya Technologies and Alto Neuroscience. QJMH has received research grant funding from Carigest S.A., German Research Foundation, Koa Health, National Institute of Health Research, Swiss National Science Foundation, and Wellcome Trust. The other authors declare no competing interests.

## References

1 Glascher, J., Daw, N., Dayan, P. & O’Doherty, J. P. States versus rewards: dissociable neural prediction error signals underlying model-based and model-free reinforcement learning. Neuron 66, 585–595 (2010).

2 Gershman, S. J. & Daw, N. D. Reinforcement learning and episodic memory in humans and animals: An integrative framework. Annu Rev Psychol 68, 101–128 (2017).

3 Mattar, M. G. & Daw, N. D. Prioritized memory access explains planning and hippocampal replay. Nat Neurosci 21, 1609–1617 (2018).

4 Zhou, C. Y., Talmi, D., Daw, N. D. & Mattar, M. G. Episodic retrieval for model-based evaluation in sequential decision tasks. Psychol Rev 132, 18–49 (2025).

5 Sagiv, Y., Akam, T., Witten, I. B. & Daw, N. D. Between planning and map building: Prioritizing replay when future goals are uncertain. Neuron 113, 4278–4292 (2025).

6 Robey, A. M., Dougherty, M. R. & Buttaccio, D. R. Making retrospective confidence judgments improves learners’ ability to decide what not to study. Psychol Sci 28, 1683–1693 (2017).

7 Nelson, T. O. Metamemory: A Theoretical Framework and New Findings. In: Psychology of Learning and Motivation. 125–173 (Academic Press, 1990).

8 Hu, X. et al. A Bayesian inference model for metamemory. Psychol Rev 128, 824–855 (2021).

9 Callaway, F., Griffiths, T. L., Norman, K. A. & Zhang, Q. Optimal metacognitive control of memory recall. Psychol Rev 131, 781–811 (2024).

10 Meyniel, F., Sigman, M. & Mainen, Z. F. Confidence as Bayesian probability: From neural origins to behavior. Neuron 88, 78–92 (2015).

11 Hangya, B., Sanders, J. I. & Kepecs, A. A mathematical framework for statistical decision confidence. Neural Comput 28, 1840–1858 (2016).

12 van den Berg, R. et al. A common mechanism underlies changes of mind about decisions and confidence. eLife 5, e12192 (2016).

13 Balsdon, T., Wyart, V. & Mamassian, P. Confidence controls perceptual evidence accumulation. Nat Commun 11, 1753 (2020).

14 Folke, T., Jacobsen, C., Fleming, S. M. & De Martino, B. Explicit representation of confidence informs future value-based decisions. Nat Hum Behav 1 (2017).

15 Boldt, A., Blundell, C. & De Martino, B. Confidence modulates exploration and exploitation in value-based learning. Neurosci Conscious 2019, niz004 (2019).

16 Nicholas, J., Daw, N. D. & Shohamy, D. Uncertainty alters the balance between incremental learning and episodic memory. eLife 11, e81679 (2022).

17 Nicholas, J. & Mattar, M. G. Episodic memory facilitates flexible decision-making via access to detailed events. Nat Hum Behav 10, 760–776 (2026).

18 Wimmer, G. E. & Shohamy, D. Preference by association: How memory mechanisms in the hippocampus bias decisions. Science 338, 270–273 (2012).

19 Vikbladh, O. M. et al. Hippocampal contributions to model-based planning and spatial memory. Neuron 102, 683–693 (2019).

20 Miller, K. J., Botvinick, M. M. & Brody, C. D. Dorsal hippocampus contributes to model-based planning. Nat Neurosci 20, 1269–1276 (2017).

21 Vaccaro, A. G. & Fleming, S. M. Thinking about thinking: A coordinate-based meta-analysis of neuroimaging studies of metacognitive judgements. Brain Neurosci Adv 2, 2398212818810591 (2018).

22 Chua, E. F., Schacter, D. L., Rand-Giovannetti, E. & Sperling, R. A. Understanding metamemory: neural correlates of the cognitive process and subjective level of confidence in recognition memory. NeuroImage 29, 1150–1160 (2006).

23 Badre, D. & Wagner, A. D. Left ventrolateral prefrontal cortex and the cognitive control of memory. Neuropsychologia 45, 2883–2901 (2007).

24 Barredo, J., Oztekin, I. & Badre, D. Ventral fronto-temporal pathway supporting cognitive control of episodic memory retrieval. Cereb Cortex 25, 1004–1019 (2015).

25 Lee, S. W., Shimojo, S. & O’Doherty, J. P. Neural computations underlying arbitration between model-based and model-free learning. Neuron 81, 687–699 (2014).

26 Kim, T. et al. Neurocomputational model of compulsivity: Deviating from an uncertain goal-directed system. Brain 147, 2230–2244 (2024).

27 Miyamoto, K., Setsuie, R., Osada, T. & Miyashita, Y. Reversible silencing of the frontopolar cortex selectively impairs metacognitive judgment on non-experience in primates. Neuron 97, 980–989 (2018).

28 Mansouri, F. A., Koechlin, E., Rosa, M. G. P. & Buckley, M. J. Managing competing goals - a key role for the frontopolar cortex. Nat Rev Neurosci 18, 645–657 (2017).

29 Seow, T. X. F., Jelinek, L., Moritz, S. & Hauser, T. U. Integrating cognitive neuroscience and clinical perspectives on metacognitive mechanisms in psychopathology. Nat Rev Psychol 5, 9–28 (2026).

30 Cockburn, J. et al. Reliability-based arbitration reveals heterogeneous model-based and model-free reinforcement learning strategies linked to compulsivity and impulsivity. Nat Commun 17, 11937 (2026).

31 Eldridge, L. L., Knowlton, B. J., Furmanski, C. S., Bookheimer, S. Y. & Engel, S. A. Remembering episodes: a selective role for the hippocampus during retrieval. Nat Neurosci 3, 1149–1152 (2000).

32 Basten, U., Biele, G., Heekeren, H. R. & Fiebach, C. J. How the brain integrates costs and benefits during decision making. Proc Natl Acad Sci USA 107, 21767–21772 (2010).

33 Bakkour, A. et al. The hippocampus supports deliberation during value-based decisions. eLife 8, e46080 (2019).

34 Bornstein, A. M. & Daw, N. D. Cortical and hippocampal correlates of deliberation during model-based decisions for rewards in humans. PLoS Comput Biol 9, e1003387 (2013).

35 Voon, V. et al. Disorders of compulsivity: a common bias towards learning habits. Mol Psychiatry 20, 345–352 (2015).

36 Gillan, C. M., Kosinski, M., Whelan, R., Phelps, E. A. & Daw, N. D. Characterizing a psychiatric symptom dimension related to deficits in goal-directed control. eLife 5, e11305 (2016).

37 Glasser, M. F. et al. The minimal preprocessing pipelines for the Human Connectome Project. NeuroImage 80, 105–124 (2013).

38 Andersson, J. L., Skare, S. & Ashburner, J. How to correct susceptibility distortions in spin-echo echo-planar images: application to diffusion tensor imaging. NeuroImage 20, 870–888 (2003).

39 Greve, D. N. & Fischl, B. Accurate and robust brain image alignment using boundary-based registration. NeuroImage 48, 63–72 (2009).

40 Spitzer, R. L., Kroenke, K., Williams, J. B. & Lowe, B. A brief measure for assessing generalized anxiety disorder: the GAD-7. Arch Intern Med 166, 1092–1097 (2006).

41 Zung, W. W. A Self-Rating Depression Scale. Arch Gen Psychiatry 12, 63–70 (1965).

42 Foa, E. B. et al. The Obsessive-Compulsive Inventory: development and validation of a short version. Psychol Assess 14, 485–496 (2002).

43 Spaniol, J. et al. Event-related fMRI studies of episodic encoding and retrieval: meta-analyses using activation likelihood estimation. Neuropsychologia 47, 1765–1779 (2009).

