## Supplementary materials for "Recall confidence gates hippocampal valuation during planning"

**Author affiliations:**
[1] Mental Health Neuroscience Department, University College London, London, UK
[2] Max Planck UCL Centre for Computational Psychiatry and Ageing Research, University College London, London, UK
[3] Department of Bio and Brain Engineering, KAIST, Daejeon, Republic of Korea
[4] Department of Brain and Cognitive Sciences, KAIST, Daejeon, Republic of Korea
[5] Center for Neuroscience-inspired AI, KAIST, Daejeon, Republic of Korea
[6] Kim Jaechul Graduate School of AI, KAIST, Daejeon, Republic of Korea

[†] Corresponding authors

**Contact information:**
Taekwan Kim, Ph.D. (tkim.neurosci@gmail.com)
Sang Wan Lee, Ph.D. (sangwan@kaist.ac.kr)


For the purpose of open access, the author has applied a Creative Commons Attribution (CC BY) licence to any Author Accepted Manuscript version arising.

### Supplementary Methods

#### Behavioral tasks

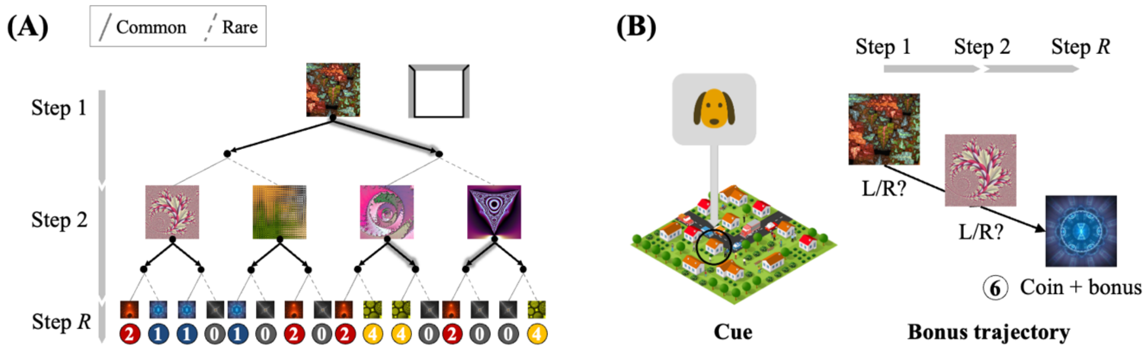


**Fig. S1. Learning and memory tasks performed on Day 1.**
**(A)** Standard two-step decision task. Each trial proceeds from Step 1 to Step *R*, with a left or right choice at Steps 1 and 2. States were represented by fractal images. Solid and

dashed lines denote common and rare transitions (30% rare). Coin number indicates value (gray, 0; blue, 1; red, 2; yellow, 4). The white collection box indicates the universal goal, under which every coin was rewarded regardless of its color. Gray highlights mark the standard trajectory, which has the highest expected value. No bonus trajectory exists in this task. **(B)** Associative encoding task. Each memory cue (an animal with its home location) was paired with one bonus trajectory in the same decision tree. Transitions were deterministic and fixed for each cue, so that the bonus trajectory was reachable. Thus, each cue had four possible choice sequences (L or R at Steps 1 and 2). "L/R?" marks the choices that participants made to find the sequence reaching the bonus trajectory. Reaching the bonus trajectory added a bonus of 5 to the coin value. The example shows the dog cue, whose bonus trajectory ends with a coin of value 6 (coin value 1 + bonus 5). All nine cue-trajectory pairs are shown in Fig. S2.

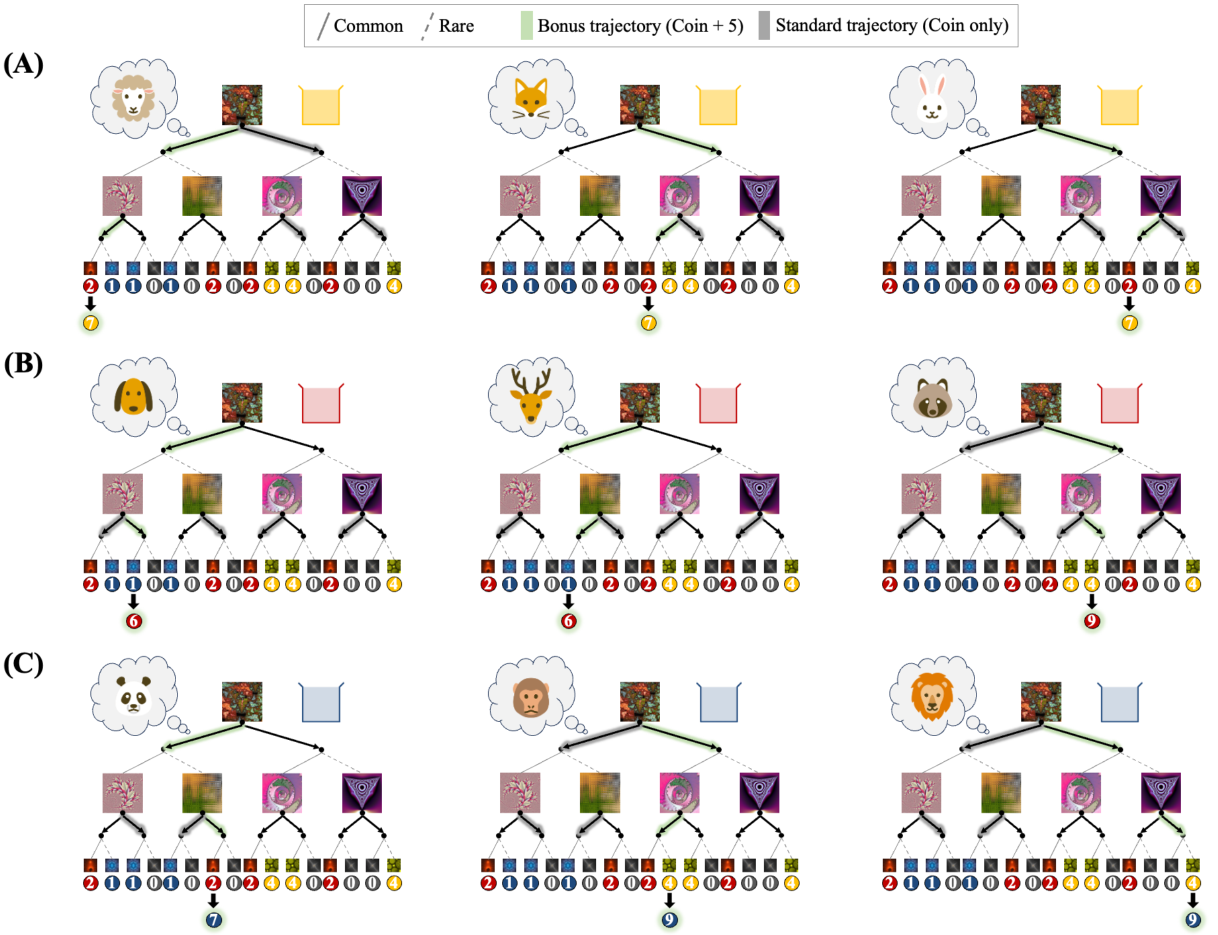


**Fig. S2. Bonus trajectories of the nine memory cues.**
Each panel shows one memory cue (inside the bubble) and its bonus trajectory (green highlight) in the decision tree. Gray highlights mark the standard trajectory. Solid and dashed lines denote common and rare transitions. The collection box beside each tree has the same color as the bonus coin of the cue. Each cue was assigned a box color for two reasons. First, the nine cues were evenly distributed across the three specific goals (panels **A**, yellow; **B**, red; **C**, blue). Second, the assigned color always differed from the original

coin color on the trajectory of the cue, so that the bonus trajectory differed from the standard trajectory for every cue. Participants were not informed of this assignment. An arrow below each tree links the original coin to the bonus coin, which has a value increased by 5. Thus, the color of the bonus coin was not determined by the coin value but by the cue group. For simplicity, only the animals are shown here. In the tasks, each cue was presented with its home location (Fig. S1B).

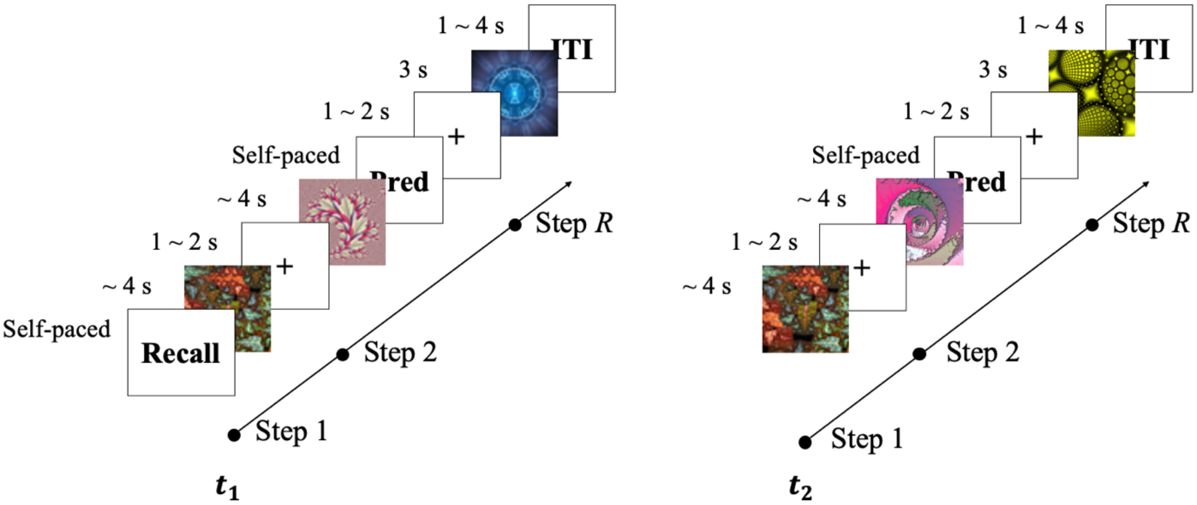


**Fig. S3. Procedure of the cued-recall two-step decision task.**
Trial timing of the two consecutive trials ($t_1$ and $t_2$) of the cued-recall two-step decision task. Screens are ordered from Step 1 (bottom) to Step $R$ (top), and the time beside each screen shows its duration. At Steps 1 and 2, the time limit for each choice was 4 s. A trial without a response within this time was recorded as missing. Recall (recall confidence judgment) and Pred (outcome prediction and its confidence judgment) were self-paced. The Recall screen appeared on $t_1$ only. At Step $R$, the terminal fractal was presented together with reward feedback for 3 s. A fixation cross (+) was displayed between steps (1–2 s), and the inter-trial interval (ITI; 1–4 s) was also presented as a fixation cross. Fixation and ITI durations were jittered uniformly. Here, the memory cue and the collection box are omitted.

#### Computational models

We compared 11 models that differ along two factors: the value computation architecture (model-free caching, model-based planning, or a hybrid of the two) and the metamemory modules governing whether cue-specific reward information enters model-based valuation. We first tested whether cue-dependent choice can emerge from incrementally cached values (M1, M2). We then determined the memory access rule within forward planners (M3–M6) and asked whether the winning access rule requires postdecisional revision (M7). Finally, we retested the metamemory modules in hybrid models that combine the model-free learner with each planner (M8–M11).

#### Model-free temporal difference learners

This family isolates the model-free component of MMRL by removing the forward planner and the metamemory modules. Behavior is driven entirely by cached action values updated from experienced reward. On each trial, the agent updated cached action values from a reward prediction error, following the MF learner in the main text:

$$\delta_{\mathrm{TD},t} = r_t + \gamma \max_a Q_{\mathrm{MF}}(s_{t+1}, a) - Q_{\mathrm{MF}}(s_t, a_t),$$

$$Q_{\mathrm{MF}}(s_t, a_t) \leftarrow Q_{\mathrm{MF}}(s_t, a_t) + \alpha \delta_{\mathrm{TD},t},$$

with learning rate $\alpha$ and discount $\gamma = 1$ over the two-step horizon. As in MMRL, the second-step update used the received reward $r_t$ and the first-step update used the value backup from the second step. Neither a transition model nor a reward table was maintained, so choices depended only on directly experienced outcomes. Action selection followed the same softmax rule as MMRL, applied to the cached values in place of $Q_{\mathrm{Hyb}}$.

**M1: shared cache Q-learning** (3 parameters). A single action-value cache $Q_{\mathrm{MF}}(s, a)$ was shared across all cues and goal contexts. Because every trial updated the same cache regardless of the presented cue, the model could acquire only the standard trajectory and could not represent bonus trajectories, with cue-contingent bonuses absorbed as reward variability. Thus, M1 provided a lower-bound reference in which cue identity did not shape choice.

**M2: cue-indexed Q-learning** (3 parameters). Action values were maintained in separate caches $Q_{\mathrm{MF}}^{k}$ and updated only on trials in which cue $k$ was presented. By indexing values to cues, M2 could acquire cue-specific action tendencies through incremental reinforcement without memory retrieval or forward planning. This model is the pure MF reduction of MMRL, recovered by setting the model-based weight $\omega = 0$. This model serves as the key control for whether cue-dependent behavior requires metamemory-guided planning or can instead emerge from cached cue-specific values.

#### Model-based planners

This family isolates the model-based components of MMRL by removing the model-free learner ($\omega = 1$) while holding the forward planner fixed. On each trial, the agent learned the state-transition model $T$ from state prediction errors and evaluated actions by backward induction over the decision tree. What varies across this family are the metamemory modules that supply the reward table entering the Bellman backup. The access rule determines whether cue-specific reward information is retrieved into valuation, and the revision module determines whether that access is revised once recall proves unreliable. Action selection followed the same softmax rule as MMRL, applied to $Q_{\mathrm{MB}}$ in place of $Q_{\mathrm{Hyb}}$.

##### 1) Memory access variants

These models differ in which reward table enters the backup: the standard table $R_{g(t)}^{\mathrm{std}}$, the cue-dependent table $R_{g(t),k(t)}^{\mathrm{cue}}$, or a confidence-gated selection between them. In all four models, access decisions made on the $C$-gated recall trial $t_1$ were carried over to the repeated cue trial $t_2$, so that memory access is evaluated independently of any subsequent revision.

**M3: memory-free planner** (3 parameters). The planner evaluated the standard reward table on every trial, $R_t(\cdot) = R_{g(t)}^{\mathrm{std}}(\cdot)$, and never accessed cue-dependent reward information. Therefore, it could plan the standard trajectory through the learned transition model but could not represent bonus trajectories, which were observed as unmodeled reward variability. M3 is the model-based counterpart to the model-free M1, providing a lower-bound planning reference in which memory does not shape choice.

**M4: ungated memory access** (3 parameters). The planner accessed the cue-dependent reward table on every cued trial irrespective of reported confidence:

$$R_t(\cdot) = R_{g(t),k(t)}^{\text{cue}}(\cdot).$$

Because access was ungated, the planner always planned toward the bonus trajectory and never withheld memory-based planning when recall was unreliable. M4 tests whether memory-guided planning requires any confidence gating.

**M5: recall confidence-gated access** (4 parameters). Access to the cue-dependent reward table was gated by recall confidence $C_{\text{recall}}$ relative to a threshold $\theta$, following the $C$-gated recall rule in the main text. Thus, the planner committed to the bonus trajectory when its recall was subjectively reliable ($C_{\text{recall},t} \geq \theta$). Otherwise, the agent planned on the standard reward table. This model instantiates confidence-gated planning without any revision of memory access after recall failure. M5 establishes whether recall confidence alone is sufficient to gate memory access.

**M6: prediction confidence-gated access** (4 parameters). This model was identical to M5 except that the gate was driven by outcome-prediction confidence $C_{\text{predict}}$ rather than $C_{\text{recall}}$. $C_{\text{predict}}$ reflects both beliefs underlying memory-guided planning but conflates memory reliability with transition uncertainty. Comparing M6 against M5 isolates whether the gating signal must be memory-specific or whether a general estimate of outcome reliability is sufficient to govern memory access.

##### 2) Postdecisional revision

The access rules above determine when the planner admits cue-specific memory into valuation but leave that decision unrevised once it is made. We therefore extended the access rule with a module that revises access on the repeated cue trial following an overconfident miss, as defined in the main text. Revision is defined only for confidence-gated planners because the module revises a confidence-based access decision rather than the outcome itself. Among the gated planners, the module was therefore added to the one with the better-supported gating signal (M5; see Supplementary Results).

**M7: recall confidence-gated access with postdecisional revision** (4 parameters). Following an overconfident miss, the planner reverted to the standard reward table on $t_2$ as defined in the main text. Thus, recall failure is treated as evidence that the memory should not inform valuation, prompting a discrete switch to a safe alternative whose availability had been confirmed by the standard reward on $t_1$. Comparing M7 against M5 isolates the fit gained by revising access according to the recall outcome.

##### Hybrid models

This family completes the MMRL architecture by combining the cue-indexed model-free learner (M2) with each of the model-based planners. On every trial, model-free and model-based values were combined into $Q_{\text{Hyb}}$ by a weighted sum with the model-based weight $\omega$. Because the model-free component is held fixed, the models differ only in the metamemory modules governing the planner. Comparison within this family therefore tests whether metamemory gating contributes to choice beyond the combination of incremental learning and standard forward planning. The gating signal was not varied here as it had already been resolved within the model-based family (M5 vs. M6). Each model adds the model-free learner to one model-based planner, so its comparison against that planner isolates the contribution of the cached model-free values.

**M8: memory-free hybrid** (5 parameters). The hybrid counterpart of M3, corresponding to the conventional hybrid model of model-based and model-free RL. M8 provides the reference for whether memory access is required once model-free and model-based values are combined.

**M9: hybrid with ungated access** (5 parameters). The hybrid counterpart of M4. Comparison against M8 isolates the benefit of retrieving cue-specific reward information into planning, irrespective of its reliability.

**M10: hybrid with recall confidence-gated access** (6 parameters). The hybrid counterpart of M5. Comparison against M9 isolates the benefit of withholding access when recall confidence is low.

**M11: hybrid with recall confidence-gated access and postdecisional revision** (6 parameters). The hybrid counterpart of M7 and the full MMRL model. Comparison against M10 determines whether postdecisional revision improves fit in the hybrid models.

### Supplementary Results

#### Model comparison

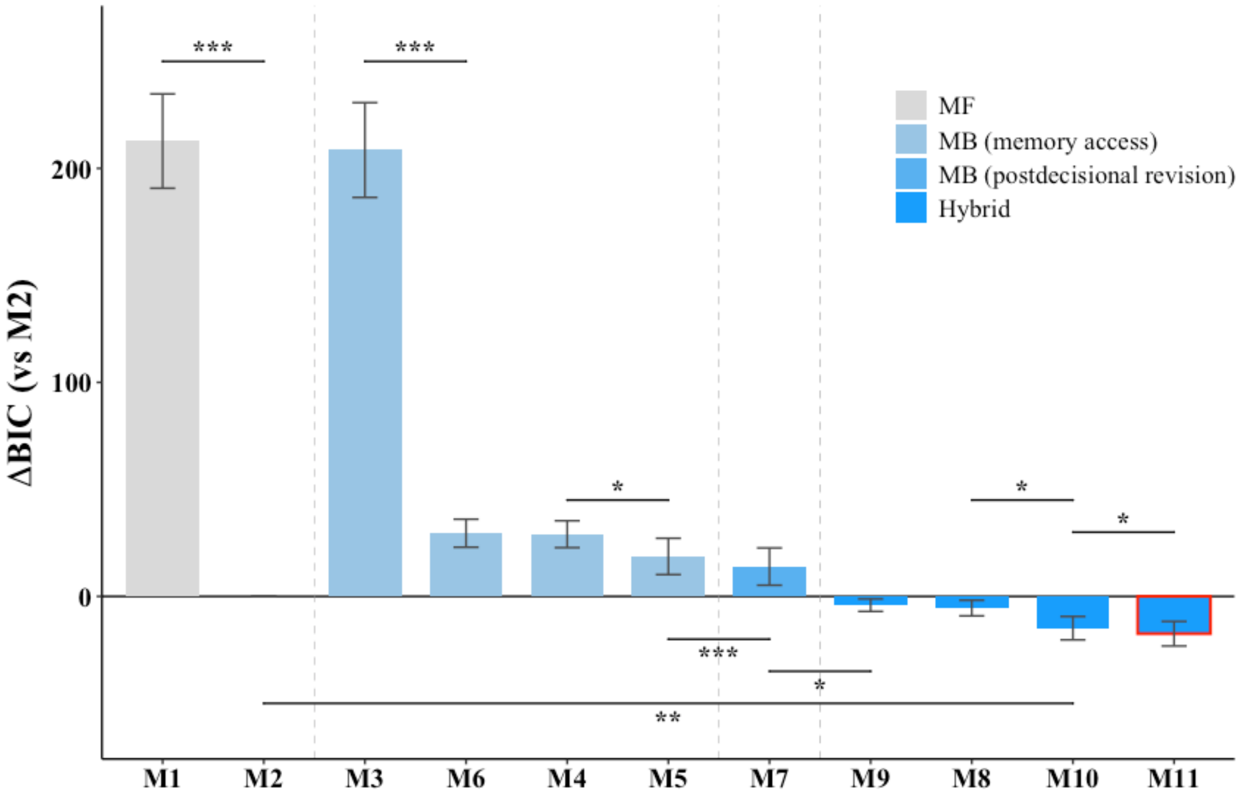


**Fig. S4. Model comparison.**
BIC differences relative to the cue-indexed model-free learner (M2), which served as the reference model ($\Delta BIC = BIC_{target} - BIC_{M2}$). M2 was chosen as the reference because it

was the best-fitting model that acquired cue-specific behavior without memory retrieval or forward planning. Bars below zero indicate a better account of choice behavior than the reference. Models are grouped and colored by family: model-free temporal difference learners (gray), model-based planners with memory access variants (light blue), the model-based planner with postdecisional revision (medium blue), and hybrid models (dark blue). Within each family, models are ordered by descending $\Delta$BIC. Bars indicate the mean across participants ($N = 37$), and error bars indicate the standard error. The red outline denotes the winning model. Brackets denote paired *t*-tests on participant-wise BIC, drawn above the bars for comparisons within a family and below the bars for comparisons across families. Brackets are shown only for pairs in which the model on the right achieved the lower BIC, and only for the leftmost model of each such set. * $p < .05$, ** $p < .01$, and *** $p < .001$.

All 11 candidate models were fit to each participant's choice data by maximum likelihood and compared by BIC. MMRL (M11) provided the best account of behavior, achieving the lowest mean BIC across participants (Fig. S4). Model ordering followed the sequential logic of the model space. Hybrid models fit better than the corresponding planners for every access rule, recall confidence-gated access outperformed any alternative access rule, and postdecisional revision improved fit further.

Storing action values separately for each cue improved fit over sharing them across cues (M2 vs. M1; $t = -9.7$, $p < .001$), indicating that participants acquired cue-specific action tendencies through incremental learning alone. Therefore, M2 served as the reference model. Although each hybrid model fit better than its corresponding planner (M8 vs. M3, M9 vs. M4, M10 vs. M5, M11 vs. M7; $p\text{s} < .001$), combining model-based and model-free values did not by itself improve fit over M2 (M8 and M9 vs. M2; $p\text{s} > .05$). Only hybrid models whose planner accessed the cue-dependent reward table based on recall confidence achieved significantly lower BIC than M2 (M10 and M11 vs. M2; $p\text{s} < .01$). Thus, what distinguished the winning models was how the planner regulated its access to memory.

Within the model-based family, accessing cue-specific reward information improved fit over never accessing it (M4 vs. M3; $t = -8.6$, $p < .001$), and gating that access by recall confidence improved fit further (M5 vs. M4; $t = -2.3$, $p < .05$). The gate was specific to metamemory. Replacing recall confidence with outcome-prediction confidence degraded fit (M6 vs. M5; $t = 2.8$, $p < .01$), indicating that the signal governing memory access tracked the reliability of the memory rather than a general estimate of outcome reliability.

In the hybrid models, however, access alone conferred no benefit. The hybrid model with ungated access fit no better than the memory-free hybrid (M9 vs. M8; $t = 0.4$, $p = .66$). Reductions in BIC emerged only once access was gated (M10 vs. M8; $t = -2.3$, $p < .05$). Therefore, retrieving cue-specific reward information was beneficial to a planner that had no other route to cue-dependent reward; however, it was redundant once cue-specific cached values were available. What the gating module contributed beyond incremental learning was not access itself but the decision of when to withhold it.

Given that the value of the gating module lay in withholding access, we finally asked whether that decision was also revised once recall proved unreliable. Reverting to the standard reward table after an overconfident miss improved fit over carrying the initial decision forward, both in the planners (M7 vs. M5; $t = -4.6$, $p < .001$) and in the hybrid models (M11 vs. M10; $t = -2.4$, $p < .05$). Therefore, metamemory controlled planning at two points: prospectively by gating whether cue-specific memory entered valuation, and retrospectively by withdrawing that access when recall failed.

#### Model identifiability

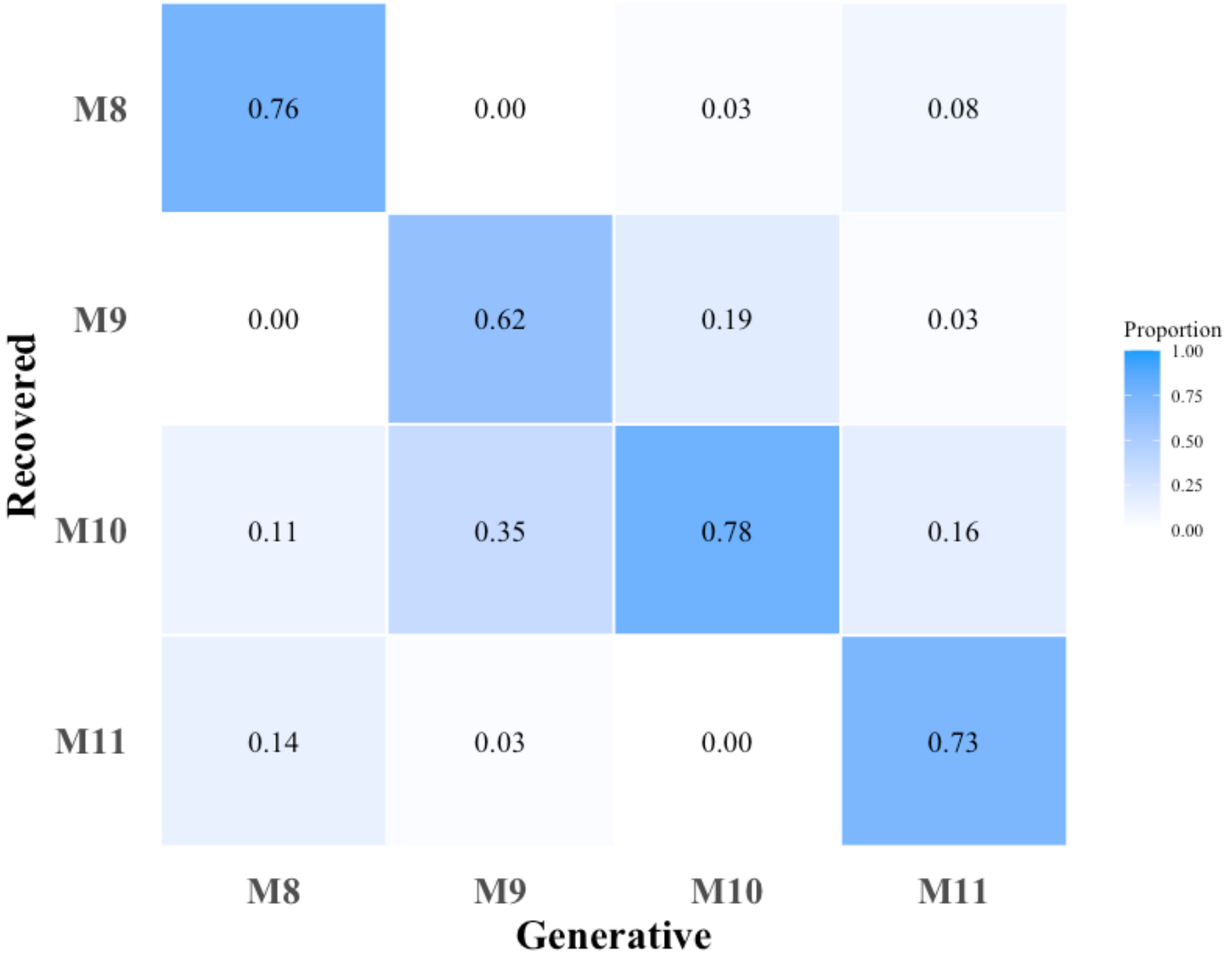



**Fig. S5. Model recovery.**
Confusion matrix for the four hybrid models. Ten datasets were simulated per participant ($N = 37$) from each generative model (columns) using that participant's best-fitting parameters. Every dataset was refit with all four models (rows). Each cell gives the proportion of participants whose simulated data were best fit by the row model, among data generated by the column model. Model fit was evaluated as the mean BIC across the datasets. Columns sum to 1, and diagonal cells indicate correct recovery (chance = 0.25). Color scale indicates proportion.

We next assessed whether the metamemory modules could be identified from choice behavior. Behavior was simulated from each of the four hybrid models and refit with all four, holding the architecture constant so that the models differed only in memory access and postdecisional revision (see Methods). All four models were recovered well above the chance level of 25%, with correct recovery ranging from 62% to 78%. Data generated by MMRL were correctly recovered in 73% of participants.

Two features of the confusion pattern bear directly on our conclusions. First, memory access was reliably identified. The memory-free and ungated-access hybrids were never mistaken for one another (0% in both directions of M8 ↔ M9). Also, the gated models were rarely confused with the memory-free hybrid (M8 → M10 or M11, 11–14%; M10 or M11 → M8, 3–8%). Second, postdecisional revision was separable from gating alone. The two gated models were rarely attributed to one another (≤ 16%). Therefore, the metamemory modules are identifiable at the level at which our conclusions are drawn.

The weakest recovery was obtained for the hybrid with ungated access (M9, 62%), with 35% of participants recovered to M10. This confusion follows from the nesting structure of the model space. M10 reduces to M9 when the confidence threshold falls below the range of reported confidence, so a gated model can reproduce ungated behavior at the cost of one additional parameter.

#### Recovery and trade-offs of parameters

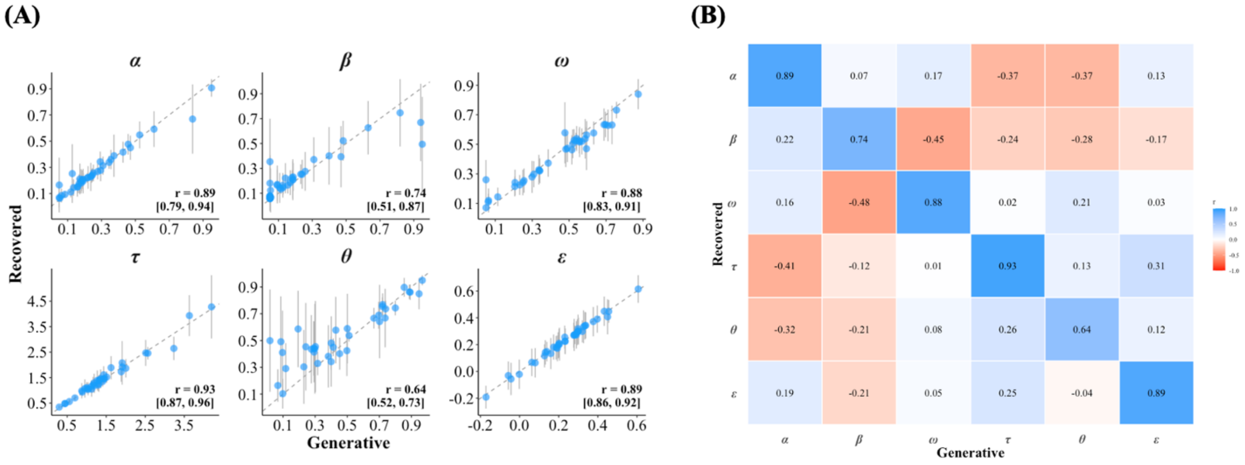


**Fig. S6. Parameter recovery and trade-offs.**
Thirty datasets were simulated per participant from MMRL using that participant's best-fitting parameters, and every dataset was refit with the same model. **(A)** Recovery of each model parameter. Each point shows one participant's recovered value averaged across the 30 datasets, plotted against the generative value. Error bars indicate ±1 SD across datasets, and the dashed line indicates perfect identifiability. Pearson correlations between generative and recovered values were computed across participants ($N = 37$) within each dataset and then averaged. Each panel reports this mean coefficient and the range across the datasets. **(B)** Correlations between every generative parameter (columns) and every recovered parameter (rows), computed as in (A). While diagonal cells are identical to the correlations shown in (A), off-diagonal cells indicate trade-offs between parameters. Color scale indicates $r$, ranging from red (−1) through white (0) to blue (1).

We assessed whether individual differences in parameter estimates could be recovered from choice behavior. Datasets simulated from MMRL were refit with the same model, and generative and recovered values were correlated across participants within each dataset (see Methods).

Four of the six parameters were recovered with mean correlations above .8: the model-free learning rate ($\alpha$; $r = .89$ with the range across datasets [.79, .94]), the model-based weight

($\omega$; $r = .88$ [.83, .91]), the inverse temperature ($\tau$; $r = .93$ [.87, .96]), and perseveration ($\varepsilon$; $r = .89$ [.86, .92]). Recovery was less reliable for the transition learning rate ($\beta$; $r = .74$ [.51, .87]) and the recall confidence threshold ($\theta$; $r = .64$ [.52, .73]) although both remained above .5 in every dataset (Fig. S6A).

To examine whether parameters traded off against one another, we correlated every generative parameter with every recovered parameter (Fig. S6B). Off-diagonal correlations were generally small, with three exceptions. The largest was a symmetric negative relation between $\beta$ and $\omega$ ($r = -.45$ and $-.48$), indicating partial redundancy between the two routes by which model-based planning gains influence over choice: faster transition learning and stronger weighting of the planner have similar consequences for behavior. Weaker symmetric trade-offs appeared between $\alpha$ and $\tau$ ($r = -.37$ and $-.41$), reflecting the familiar exchange between model-free learning rate and choice stochasticity, and between $\alpha$ and $\theta$ ($r = -.37$ and $-.32$). These trade-offs were small to moderate but did not prevent recovery of the parameters they involved.

#### Symptom-related variation in memory-guided planning

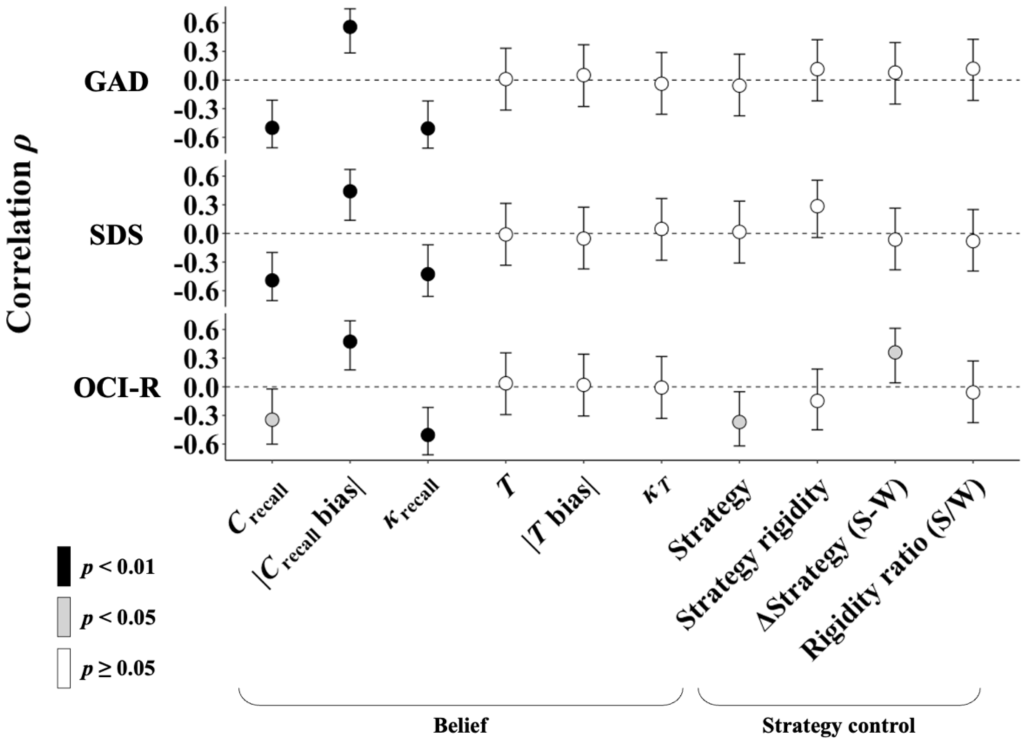


**Fig. S7. Symptom-related variation in belief calibration and strategy control.**
Spearman correlations between self-reported symptom scores and behavioral indices in healthy participants ($N = 37$). Rows show anxiety (Generalized Anxiety Disorder scale, GAD), depressive (Zung Self-Rating Depression Scale, SDS), and obsessive-compulsive (Obsessive-Compulsive Inventory-Revised, OCI-R) total scores. Columns are grouped into belief indices (left) and strategy control measures (right). Belief indices include recall confidence ($C_{recall}$), recall-confidence bias magnitude ($|C_{recall}$ bias|), and recall-calibration reliability ($\kappa_{recall}$), followed by the corresponding indices for transition belief ($T$, $|T$ bias|, and $\kappa_T$). Strategy control measures include overall reliance on model-based control (Strategy), its trial-wise rigidity and their cue

effects. Positive strategy difference ($\Delta$strategy; strong minus weak) indicates a stronger fallback to model-free control under weak cues. Negative log rigidity ratios (strong over weak) indicate greater flexibility under strong cues. Dots indicate correlation coefficients, and error bars indicate 95% confidence intervals. Fill color denotes significance level: black, $p < .01$; gray, $p < .05$; white, $p \geq .05$.

**Table S1. Candidate computational models.**

| Model | Architecture | Memory access | Postdecisional revision | Model parameters | Relation to MMRL |
| --- | --- | --- | --- | --- | --- |
| *Model-free learners* | | | | | |
| **M1** | MF (shared cache) | – | – | $\alpha, \tau, \varepsilon$ | $\omega = 0$, cache not indexed by cue |
| **M2** | MF (cue-indexed cache) | – | – | $\alpha, \tau, \varepsilon$ | $\omega = 0$ |
| *Model-based planners* | | | | | |
| **M3** | MB | Memory-free | – | $\beta, \tau, \varepsilon$ | $\omega = 1$, gate held closed |
| **M4** | MB | Ungated | – | $\beta, \tau, \varepsilon$ | $\omega = 1$, gate held open |
| **M5** | MB | $C_{\text{recall}}$-gated | – | $\beta, \tau, \varepsilon, \theta$ | $\omega = 1$, no revision |
| **M6** | MB | $C_{\text{predict}}$-gated | – | $\beta, \tau, \varepsilon, \theta$ | $\omega = 1$, different gating signal, no revision |
| **M7** | MB | $C_{\text{recall}}$-gated | Yes | $\beta, \tau, \varepsilon, \theta$ | $\omega = 1$ |
| *Hybrid models* | | | | | |
| **M8** | Hybrid | Memory-free | – | $\alpha, \beta, \omega, \tau, \varepsilon$ | Gate held closed |
| **M9** | Hybrid | Ungated | – | $\alpha, \beta, \omega, \tau, \varepsilon$ | Gate held open |
| **M10** | Hybrid | $C_{\text{recall}}$-gated | – | $\alpha, \beta, \omega, \tau, \varepsilon, \theta$ | No revision |
| **M11** | Hybrid | $C_{\text{recall}}$-gated | Yes | $\alpha, \beta, \omega, \tau, \varepsilon, \theta$ | Full model |

$C_{\text{predict}}$, outcome-prediction confidence; $C_{\text{recall}}$, recall confidence; MB, model-based learning; MF, model-free learning; MMRL, metamemory-based reinforcement learning; $\alpha$, model-free learning rate; $\beta$, transition learning rate; $\omega$, model-based weight; $\tau$, inverse temperature; $\varepsilon$, perseveration; $\theta$, recall confidence threshold.

**Table S2. Brain activation for model-derived and behavioral signals during cued-recall decision-making.**

| Brain region | MNI coordinate | Brodmann Area | One-sample *t*-test | |
| --- | --- | --- | --- | --- |
| | | | $t$ | $P_{FWE}$ |
| *GLM 1* | | | | |
| $Q_{Hyb}$ | | | | |
| R OFC medial | 6, 34, -14 | 11 | 6.7 | < .001 |
| L Caudate | -16, 26, 6 | – | 5.8 | < .001 |
| L SMA | -8, -16, 60 | 6 | 5.5 | .001 |
| L HPC | -20, -14, -16 | – | 4.8 | .003[†] |
| R HPC | 28, -16, -12 | – | 3.6 | .039[†] |
| *GLM 2* | | | | |
| $\delta_{TD} \wedge \delta_T$ | | | | |
| R Insula | 38, 24, 0 | 13 | 6.9 | < .001 |
| R IPS | 36, -62, 46 | 39 | 5.6 | < .001 |
| L IPS | -36, -66, 50 | 7 | 5.3 | .033 |
| R ACC | 4, 36, 36 | 8 | 5.1 | < .001 |
| R dlPFC | 40, 12, 54 | 8 | 5.0 | < .001 |
| *GLM 3* | | | | |
| $C_{recall}$ **RT** | | | | |
| L PHG | -28, -42, -14 | 37 | 8.2 | < .001[*] |
| R PHG | 34, -30, -14 | 36 | 4.8 | .004[†] |
| $C_{predict}$ **RT** | | | | |
| *n.s.* | – | – | – | – |
| $\Delta Q_{recall}$ | | | | |
| L IFG | -48, 44, 8 | 46 | 6.0 | .043[*] |
| R Fusiform | 36, -58, -18 | 37 | 5.6 | .009 |
| R IFG | 52, 38, 10 | 46 | 5.0 | .021 |
| L Fusiform | -34, -54, -18 | 37 | 4.7 | .002 |
| $C_{recall}$ | | | | |
| *n.s.* | – | – | – | – |
| $C_{predict}$ | | | | |
| L dmPFC | -12, 48, 20 | – | 6.7 | < .001 |
| Vermis VII | 6, -62, -26 | – | 5.7 | < .001 |
| R PCC | 4, -28, 46 | 31 | 5.5 | < .001 |
| $\text{Miss}_{recall}$ | | | | |
| R Caudate | 18, 26, 8 | – | 8.4 | < .001 |

| | | | | |
|---|---|---|---|---|
| L Caudate | -16, 12, 18 | – | 7.6 | < .001 |
| L FPC | -4, 58, 0 | 10 | 7.5 | < .001 |

ACC, anterior cingulate cortex; dlPFC, dorsolateral prefrontal cortex; dmPFC, dorsomedial prefrontal cortex; FPC, frontopolar cortex; GLM, general linear model; HPC, hippocampus; IFG, inferior frontal gyrus; IPS, intraparietal sulcus; *n.s.*, not significant; OFC, orbitofrontal cortex; PCC, posterior cingulate cortex; PHG, parahippocampal gyrus; SMA, supplementary motor area.

^, conjunction; [*] peak-level whole-brain correction; [†] peak-level small-volume correction. Otherwise, cluster-level FWE-correction.

**Table S3. Functional coupling of metamemory-related regions for weak relative to strong cues.**

| **Brain region** | **MNI coordinate** | **Brodmann Area** | **One-sample *t*-test** | |
| --- | --- | --- | --- | --- |
| | | | $t$ | $P_{FWE}$ |
| **L PHG seed** | | | | |
| *n.s.* | – | – | – | – |
| **R PHG seed** | | | | |
| L FPC | -4, 54, 2 | 10 | 4.7 | .018 |
| **L IFG seed** | | | | |
| L HPC | -26, -14, -14 | – | -4.0 | .017[†] |
| R IPS | 50, -48, 52 | 40 | 4.0 | .035 |
| **R IFG seed** | | | | |
| R IPS | 52, -54, 44 | 39 | 4.8 | .016 |
| **L FPC seed** | | | | |
| L Caudate | -16, 24, 10 | – | 4.5 | .035 |
| **L HPC seed** | | | | |
| *n.s.* | – | – | – | – |
| **R HPC seed** | | | | |
| *n.s.* | – | – | – | – |

FPC, frontopolar cortex; HPC, hippocampus; IFG, inferior frontal gyrus; IPS, intraparietal sulcus; *n.s.*, not significant; PHG, parahippocampal gyrus.

[†] peak-level small-volume correction. Otherwise, cluster-level FWE-correction.
